# An allosteric network of residues controls Kv2.1 conductance in response to extracellular K^+^

**DOI:** 10.64898/2026.12.14.774018

**Authors:** Danielle M. Heebner, Matthew J. Harper, Ana I. Fernández-Mariño

## Abstract

Ion gradients fluctuate during cellular activity, modifying the ability of ion channels to shape electrical signaling. Increases in extracellular potassium (K^+^) reduce the electrochemical driving force for K^+^ efflux and reduce the outward currents that regulate excitability. Yet, Kv2.1 maintains its macroscopic currents by increasing its conductance as driving force declines. The molecular mechanisms underlying this compensatory response are poorly understood. Here, we identify a network of residues in the outer pore of Kv2.1 that allosterically couples extracellular permeant ions to selectivity-filter function, enabling the channel to adjust its conductance in response to changes in the ionic environment. Within this pathway, we identify residue I369 as a key determinant of both this coupling and the sensitivity of Kv2.1 conductance to extracellular K^+^. Our findings reveal that a network of residues surrounding the Kv2.1 selectivity filter translates extracellular ion fluctuations into changes in conductance, suggesting intrinsic machinery for sustaining repolarizing currents in a dynamic ionic environment.

## INTRODUCTION

Voltage-gated potassium channels (Kv) constitute one of the largest ion channel families encoded by the human genome^1, 2^. Kvs regulate diverse physiological processes, including cardiac function, neuronal firing, muscle contraction, immune responses, and hormone release^3–7^. At the cellular level, Kvs help set the membrane potential and regulate excitability by promoting membrane repolarization after depolarization^8^. Structurally, Kv channels assemble as tetramers, with each monomer containing six transmembrane helices (Fig. 1a). The first four helices (S1-S4) form the voltage-sensing domain (VSD), with S4 serving as the principal voltage-sensing helix. The S5 and S6 helices and their re-entrant linker (P-loop) form the pore domain containing the turret and the selectivity filter (SF) with the potassium (K^+^) signature sequence.

**Figure 1.**
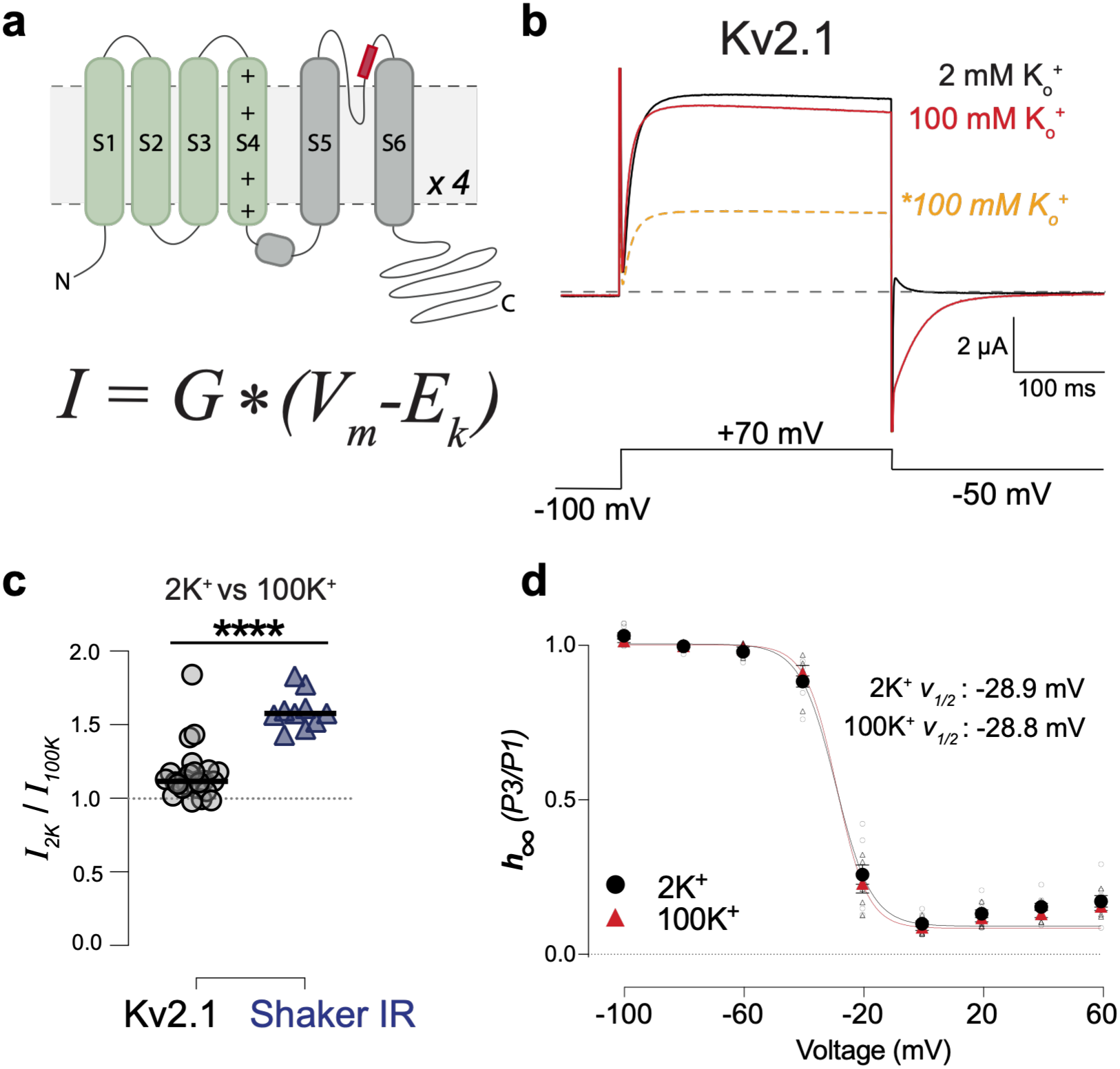
Kv2.1 currents maintain their size as driving force decreases with elevations in extracellular K^+^. **a.** (*upper*) Cartoon representation of a single Kv2.1 monomeric subunit. In green, four transmembrane helices comprise the voltage-sensing domain S1-S4, with the S4 voltage sensor denoted by grey plus charges. In grey, the S5-S6 helices form the pore domain, with the P-loop between them containing the turret (*red box*) and selectivity filter signature sequence. (*lower*) Equation describing how current magnitude (*I*) is the product of macroscopic conductance (*G*) and the driving force for K^+^, which is determined by the difference between the membrane potential, *Vm*, and the reversal potential for K^+^, *Ek.* **b**. Kv2.1 macroscopic outward currents recorded in external solution containing either 2mM K^+^ (*black*) or 100mM K^+^ (*red*) by stepping to +70mV. A - 50mV voltage step was used to elicit tail currents with an equivalent driving force magnitude of 50mV in both conditions. The orange dotted trace represents the theoretical outward current that would be expected in 100mM K^+^ compared to 2mM K^+^ at +70mV. Grey dashed line denotes zero current. **c**. Quantification of Kv2.1 and Shaker IR steady-state current magnitude in external solution containing 2mM K^+.^ Each point represents the 2mM K^+^ current amplitude normalized to the corresponding paired recording in the same oocyte in 100mM external K^+^. Kv2.1: n= 25 N=8, Shaker IR: n=10, N=3. Each point represents a single oocyte. Lines are mean ± SEM. Two-tailed t-test, t=8.221, df=24.20, CI=0.3227 to 0.5472, r^2^=0.7363, p value < 0.0001. **d.** Plot of the fraction of Kv2.1 inactivated channels in 2mM *(black circles*) and 100mM (*red triangles*) external K^+^ recording solution. Half-inactivation voltages (V1/2) were obtained by fitting the Boltzmann equation to inactivation-voltage curves of individual oocytes; then the V1/2 values were averaged (Figure S1). Each oocyte was recorded in both 2mM and 100mM K^+^. n= 5, N=2. Data represented as mean ± SEM. Replicates of n=cells, N= biological replicates. t= t value, df= degrees of freedom, CI=95% confidence interval, r^2^=effect size. p-value < 0.12 (ns), 0.033 (*), 0.002 (**), <0.001(***), <0.0001(****). ns= not significant.

In excitable cells, such as neurons, ion gradients fluctuate constantly. Repetitive firing increases the local K^+^ concentration in the small extracellular space, changing the driving force for K^+^ ions ^9, 10^. In all cells, ionic driving force controls K^+^ current magnitude, defined as the difference between the membrane potential (V_m_) and the ion’s Equilibrium potential (E_K_) as defined by the Nernst equation (*see Materials and Methods*). Changes in driving force directly affect macroscopic current density according to the conductance expression of Ohm’s law, (I=G*(DF)), (where I is the macroscopic current, G is the macroscopic conductance and driving force is DF (V_m_-E_K_) for the ion (Fig. 1a)). The equation predicts that an increase in driving force will produce a larger macroscopic current, while a decrease will produce a smaller current. For example, at +70 mV, the current elicited in extracellular 100mM K^+^ (EK=∼0mV, note that the intracellular K^+^ concentration in an oocyte is around 100-108mM^11^) should be ∼57% smaller than in 2mM K^+^ (EK = ∼ −98 mV) as predicted by the Nernst Equation (Fig. 1a,b). K^+^ currents produced by the classical Shaker and other Kv1s generally follow this trend^12–14^; however, Kv2.1 macroscopic currents maintain their size despite changes in driving force (Fig. 1 a-c), suggesting another factor compensates for these changes. According to Ohm’s law, the simplest explanation is that Kv2.1 adjusts its conductance accordingly to maintain current density. In fact, early studies measuring Kv2.1 single-channel currents reported that extracellular K⁺ directly modulates Kv2.1 single-channel conductance and open probability^14, 15^. However, **the molecular mechanism by which Kv2.1 detects changes in extracellular K^+^, and how those changes regulate macroscopic conductance, is not known.**

In this manuscript, we investigated the molecular mechanism by which extracellular K^+^ modulates Kv2.1 macroscopic conductance. We identified a network of residues spanning the entire outer pore that allosterically couples extracellular permeant ions to the SF and thereby controls channel conductance. Additionally, we found that I369, a residue along this pathway behind the SF, acts as a switch that controls ion permeation, rendering Kv2.1 currents more controlled by driving force. This previously unrecognized pathway in the outer pore of Kv2.1 primarily alters macroscopic conductance, revealing a distinct mode of structural modulation of the SF. Our results fit into the landscape of K^+^ channel knowledge in which structural rearrangements of the SF regulate ion channel conductance and permeation^12, 16–21^.

## RESULTS

### 1. Extracellular K+ does not regulate Kv2.1 macroscopic conductance via inactivation

Extracellular K^+^ is known to regulate Kv channel currents^12, 22, 23^. In classical, well-studied Kv channels like Shaker, Kv1.2, and Kv1.3, increased extracellular K^+^ concentration promotes K^+^ occupancy at the outermost site of the Kv channels SF^24–29^. This stabilizes the filter in a conductive conformation that competes with C-type inactivation, a type of inactivation that decreases current by dilating the outer section of the SF^12, 27^. Conversely, reduced ion occupancy produced by low extracellular K⁺^24, 27^, or point mutations (W434F) that favor dilation of the SF, promote entry into the nonconducting, C-type inactivated state^24, 30^. Thus, slowing of inactivation by high extracellular K⁺ is commonly considered a functional hallmark of C-type inactivation.

One could predict that the Kv2.1 increase in macroscopic current could be mechanistically linked to a reduction in C-type inactivation. However, previous work demonstrated that Kv2.1 i) does not undergo classical Shaker-like C-type inactivation^31^, ii) mutations in the pore region that affect C-type inactivation in Shaker do not affect Kv2.1 inactivation^31–33^, and importantly, iii) extracellular K^+^ does not modulate the Kv2.1 mechanism of inactivation^34–37^.

We first needed to confirm previous findings by testing Kv2.1 inactivation properties in our own hands to rule out K^+^-dependent modulation. We performed Two-Electrode Voltage-Clamp (TEVC) experiments by overexpressing the rat isoform of Kv2.1 in Xenopus laevis oocytes (*see Materials and Methods)* and used a three-pulse protocol to test the amount of inactivation as a function of voltage. We used a brief, initial pulse (P1) to +60 mV to open the channels, followed by a brief closure to −100 mV, then a second test pulse (P2) for 20 seconds to allow for channels to inactivate at various voltages, followed by a final third test pulse (P3) to +60 mV to measure the fraction of inactivated channels as a function of P2 voltage^31^. Our results confirmed that neither steady-state slow inactivation nor kinetics were significantly affected by changes in extracellular K+ (Supp Fig. 1, Fig. 1d).

Next, we introduced a point mutation into the turret region of the pore domain, W365F, the analogous mutation to W434F in Shaker^30, 38^ (W436F in Kv1.3^39^). W434F speeds C-type inactivation such that only gating currents are visible due to breakage of a stabilizing H-bond with a neighboring aspartate^40^. In Kv2.1, substitution of W365 with phenylalanine, which removes the indole H-bond donor group while preserving the aromatic character, produced ionic currents comparable to that of Kv2.1-WT^31^ (Supp. Fig. 2). In fact, we observed a ∼14 mV hyperpolarizing shift in voltage dependence of activation that favors channel opening (Supp. Fig. 2e,f). Our results support previous claims of inactivation independence from external K^+^, prompting us to rule out inactivation as the underlying mechanism for the effect of increased extracellular K+ concentration on Kv2.1 currents.

### 2. Residue K387 profoundly affects external K^+^ dependency of Kv2.1 currents

To understand the mechanisms by which external K^+^ modulates Kv2.1 macroscopic conductance, we leveraged a clinical, epileptic encephalopathy-associated mutation (hKv2.1-K391N^41^, K387N^31^ in the rat isoform (*see Materials and Methods*) located at the top of S5 helix in the pore domain (Figure 2a). K387N was a good candidate for our investigation as it drastically changed the response to extracellular K⁺ (Fig.2b,c). We evaluated the external K^+^ dependency of the Kv2.1-K387N mutant by overexpressing the construct in *X. laevis* oocytes and recording the currents using TEVC. In response to low extracellular K^+^ concentrations (2mM to approximate the physiological range), we observed very low current densities (Fig. 2b,c). We increased the K^+^ concentration to 10mM (Supp Fig 3), and then to 100mM to maximize the difference in driving force. After eliciting a family of currents in response to depolarizing voltages from a holding potential of −100 mV to +70mV for 300ms, we observed a drastic potentiation of both peak current amplitude (Fig. 2b,d) and macroscopic conductance in 100mM (100K^+^) versus 2mM (2K^+^) extracellular K^+^ recording solution (Fig. 2e) (*see Materials and Methods*). In 100mM K^+^, macroscopic currents also displayed biphasic behavior, where a first component rapidly decayed until reaching a second, sustained component that remained stable over 20 seconds (Fig. 2b and Supp Fig. 3c).

**Figure 2.**
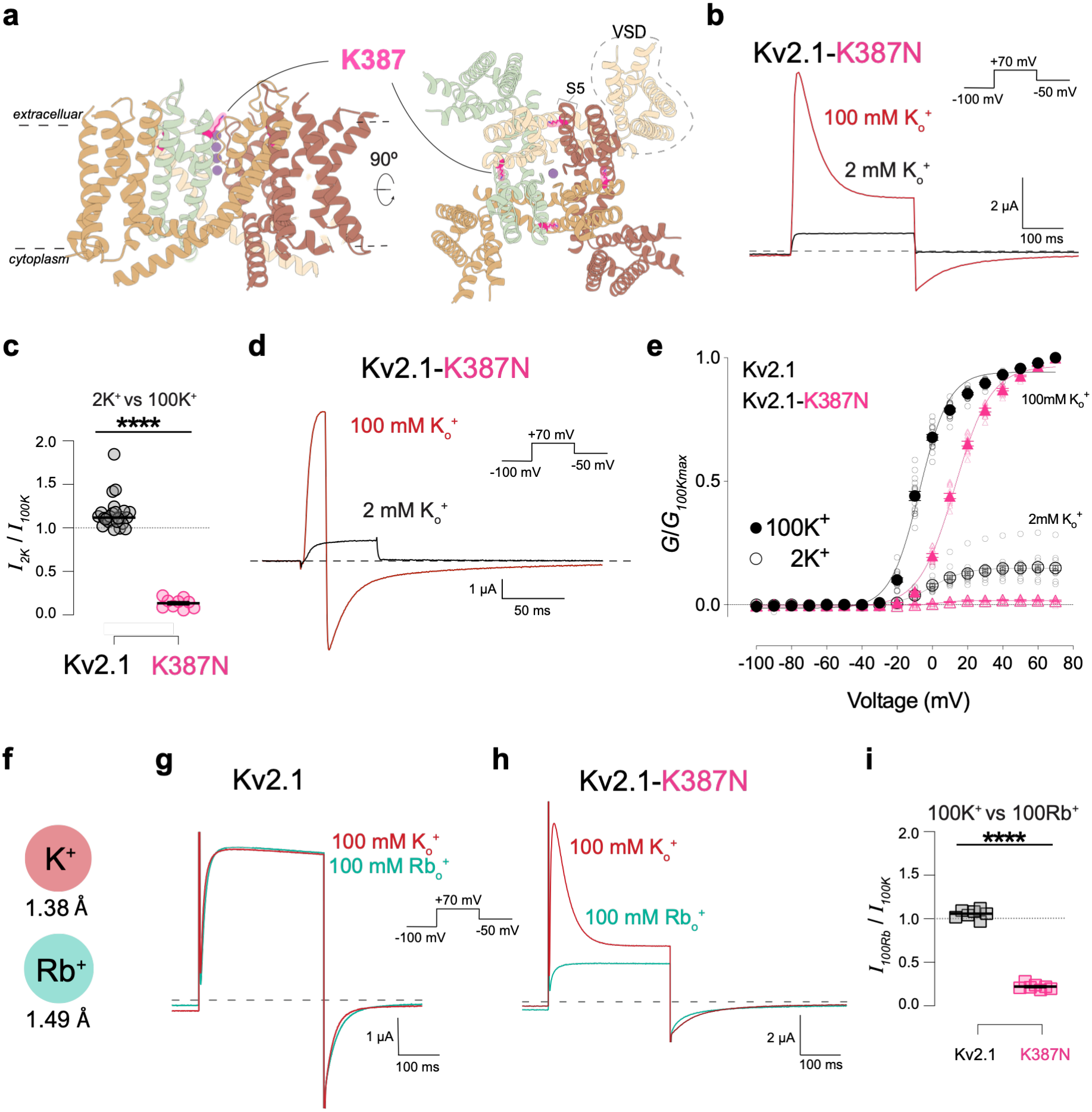
Kv2.1-K387N macroscopic currents exhibit drastically altered external K^+^ sensitivity. **a.** Side and top view of cryo-EM structure of the rat Kv2.1 channel (8SD3) rendered as a cartoon and differentially colored by subunit, highlighting residue K387 (*pink*) located at the top of the S5 helix in the peripheral outer pore at a subunit interface. One VSD is encircled with a dotted line**. b.** Macroscopic current traces elicited at +70mV for the Kv2.1-K387N mutation in extracellular 2mM and 100mM K^+^, recorded in TEVC using the pulse protocol depicted. **c.** Quantification of Kv2.1 (*black*) and Kv2.1-K387N (*pink*) peak current magnitude at +70mV in 2mM and 100mM external K^+,^ normalized to the 100mM K^+^ condition recorded from the same oocyte. Each point represents a single oocyte. Kv2.1: n= 25 N=8, K387N: n=10, N=6. Line represents mean ± SEM. t=25.68, df=31.76, CI=−1.106 to −0.9437, r^2^=0.9540, p value < 0.0001**. d.** Same as panel b, but with a shorter pulse protocol to obtain tail currents before inactivation. Shown is a P/-4 leak-subtracted trace. **e.** Macroscopic conductance measured from tail currents using the protocol shown in panel d were normalized by the driving force at 2mM and 100mM K^+^ following the relationship *I*=*G*\*(*Vm-Ek)*, then normalized by the maximum current level at 100mM K^+^. 2mM and 100mM K^+^ data are shown as paired recordings for Kv2.1-wild type (*black circles*) and Kv2.1-K387N (*pink triangles*). Kv2.1: n= 16 N=7, K387N: n=10, N=3. Small, empty symbols represent single oocytes. Large, filled symbols represent mean ± SEM. **f.** Cartoon depicting the diameter of dehydrated potassium and rubidium ions. **g.** Macroscopic Kv2.1 or (**h**) Kv2.1-K387N current traces recorded in from the same oocyte at +70mV recorded in extracellular 100mM K^+^ or 100mM Rb^+^ using TEVC with the pulse protocol depicted. **i.** Quantification of Kv2.1 wild-type (*black squares*) or Kv2.1-K387N (*pink squares*), current magnitude recorded in external 100mM Rb^+^ normalized to a paired 100mM K^+^ recording. Each point represents a single oocyte. Kv2.1: n= 7 N=2, K387N: n=7, N=2. Line represents mean ± SEM. T-test, t=36.75, df=10.06, CI=−0.8902 to −0.7885, r²=0.9926, p value < 0.0001. Grey dotted lines denote zero current. Replicates of n= cells, N= biological replicates t= t value, df= degrees of freedom, CI=95% confidence interval, r^2^=effect size. p- value < 0.12 (ns), 0.033 (*), 0.002 (**), <0.001(***), <0.0001(****). ns= not significant.

These results contradict what is predicted by the decrease in driving force upon increasing extracellular K^+^ concentrations (Fig. 1). Intrigued by the heightened sensitivity to external K^+^ concentrations of the mutant channel currents, we wondered how a residue located at the periphery of the outer pore (K387, Fig. 2a) could influence ionic permeation. We then hypothesized that this effect could arise from changes in the SF that altered interactions with permeating K^+^. To test this, we first considered a possible sodium (Na^+^) blocking effect as responsible for the observed current behavior^42, 43^. Since our solutions are bi-ionic, containing Na^+^ and K^+^ (*see Materials and Methods*) we substituted extracellular Na^+^ for the impermeant NMDG. However, we did not observe any obvious effect of NMDG vs Na^+^ in either Kv2.1-WT or K387N currents (Supp Fig.4).

We then turned to classical permeant ion replacement experiments^12, 18, 44^ where we exchanged K^+^ for equimolar rubidium (Rb^+^) in our extracellular recording solution (*see Materials and Methods*). Due to the very similar dehydrated size (K^+^ 1.38A and Rb^+^ 1.52A), Rb^+^ has long been considered and used as an analog for K^+^^18^ (Fig. 2f). We then studied the currents of Kv2.1-WT and Kv2.1-K387N in response to solutions containing extracellular Rb^+^ with the same TEVC protocols. The currents of Kv2.1-WT appeared indifferent to the Rb^+^/K^+^ substitution, producing indistinguishable currents (Fig. 2g,h,i). However, to our surprise, when testing the K387N mutant, extracellular Rb^+^ evoked drastically different currents than observed in the equimolar K^+^ condition (Fig. 2b,g,i). The first fast-decaying component of the current disappears, leaving only the sustained second component, suggesting that the SF of the K387N mutant distinguishes between these two ionic species, and that a conformational change may underlie the observed macroscopic current changes.

To understand how K387N modifies channel function and extracellular K^+^ response, we systematically substituted the native lysine with amino acids possessing different physicochemical properties (Supp Fig. 5,6,7). Unfortunately, none of the substitutions reproduced the biphasic current phenotype observed from K387N. However, the majority (ten) of the tested substitutions retained the exaggerated increase in current density in response to elevated extracellular K^+^ (Supp Fig. 5, Group B). Five mutants did not produce ionic currents (Group C). Three displayed behaviors more similar to WT (Group A), but with altered biophysical properties, such as shifts in voltage dependence (Supp Fig. 5-7). These results were perplexing, as it was not obvious what property of these side chains was responsible for the behavior observed in K387N (see Discussion).

With no clear answer from this set of experiments, we considered again how the peripheral K387 position could modify ion permeation. We considered established work describing how SF flexibility, together with broader structural plasticity, shapes permeation in selective K^+^ channels^12, 16–20, 45–48^. Together with our Rb^+^/K^+^ results, we hypothesized structural packing throughout the outer pore could propagate conformational changes from the periphery where K387 resides, to the central SF. We analyzed a possible correlation and found an interesting trend when comparing changes in conductance and side-chain volume at position 387^49, 50^ (Supp Fig. 5b), in agreement with this hypothesis.

### 3. Allosteric network couples peripheral K387 to the selectivity filter (SF)

Motivated by this idea of outer pore structural packing from our observed trend in side chain volume and changes in conductance, we evaluated the structural basis of extracellular K⁺ sensitivity in Kv2.1. We compared recently determined cryo-EM structures obtained under low- (∼1 mM) and high-K⁺ (300mM) conditions^26, 31^ (Fig. 3a). Structure superposition revealed discrete, K⁺-dependent conformational rearrangements spanning the entire outer pore, from K387 to the selectivity filter (Supp. Videos 1,2). We identified a potential pathway of residues from K387 to the selectivity filter that included W365, I369, and ended with the central, pore-lining residue Y376 in the signature sequence (GYG) of the SF (Fig. 3a). Y376 is particularly interesting as it is GYG motif resident side chain whose carbonyl backbone comprises a K^+^ binding site (S1) which is lost in the low K^+^ structure. We used site-directed mutagenesis to modify side chain volume within residues of the pathway to test whether these allosteric pathway residues influence the changes we observed in Kv2.1macroscopic conductance.

**Figure 3.**
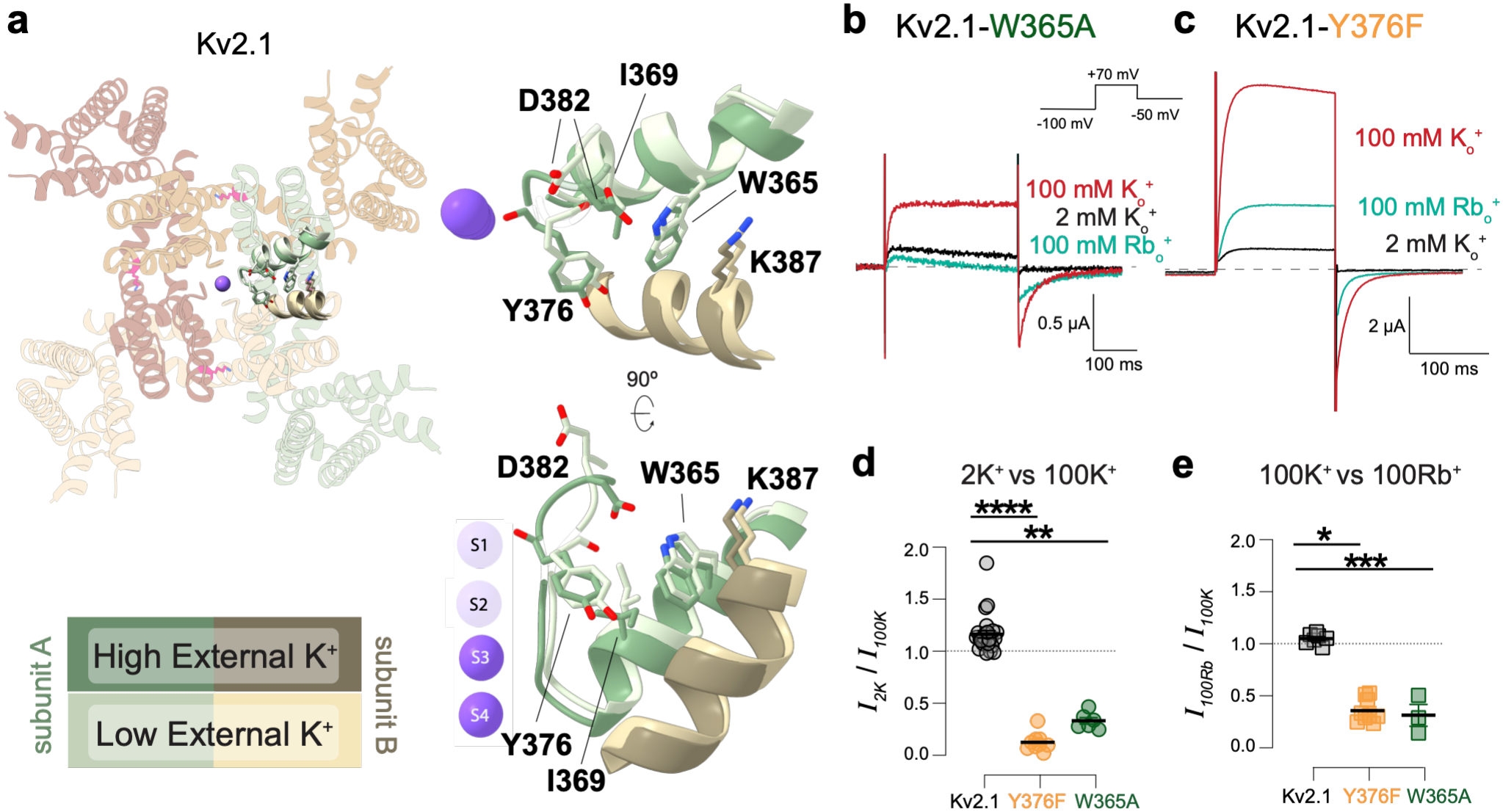
Mutations along the allosteric pathway from K387 to the selectivity filter mimic the disrupted K387N external K^+^ response. **a.** Superimposed cryo-EM structures of Kv2.1 in high, 300mM external K^+^ (*8SD3,* 2.95 Å, *darker color)* and low, ∼1 mM external K^+^ (*9o11,* 3.30 Å, *lighter color*) exhibit distinct structural arrangements. Models were rendered in ChimeraX (*see Materials and Methods*) with subunits shown in two different colors (*green, tan*). Opaque purple spheres represent two potassium ions resolved in the selectivity filter of the high extracellular K^+^ structure, while the upper two sites S1 and S2 (*lighter purple spheres*) indicate missing K^+^ ion density in the low extracellular K^+^ structure. (*right)* Zoom view of the bolded region containing the selectivity filter and turret of Kv2.1 shown to the left. Side chain residues from the hypothesized pathway are labeled. **b.** Macroscopic currents from Kv2.1-W365A or **(c)** Kv2.1-Y376F shown at +70 mV, recorded in external 2mM K^+^ (*black*), 100mM K^+^ (*red*), and 100mM Rb^+^ (*teal*) in the same oocyte using a pulse protocol depicted. Grey dashed line denotes zero current. **d.** Quantification of current magnitude from Kv2.1 wild-type (*black circles*), Kv2.1-Y376F (*orange circles*), and Kv2.1-W365A (*green circle*s), recorded in external 2mM K^+^ normalized to the corresponding paired 100mM K^+^ recording. Each point represents a single oocyte. Kv2.1: n= 25, N=8, W365A: n=7, N=2, Y376F: n=9, N=2. Line represents mean ± SEM. Kruskal-Wallis with Dunnett’s, df=2, adjusted p values: Y376F: p < 0.0001; W365A: p= 0.0013. **d.** Quantification of current magnitude from Kv2.1 wild-type (*black squares*), Kv2.1-Y376F (*orange squares*), and Kv2.1-W365A (*green squares*) recorded in external 100mM Rb^+^ normalized to the corresponding paired 100mM K^+^ recording. Each point represents a single oocyte. Kv2.1: n= 7, N=2, W365A: n=4, N=2, Y376F: n=9, N=2. Lines represent the mean ± SEM. Kruskal-Wallis with Dunnett’s, df=2, adjusted p values: = Y376F: p= 0.0116; W365A: p = 0.0003. Replicates of n= cells, N= biological replicates. df= degrees of freedom. p value < 0.12 (ns), 0.033 (*), 0.002 (**), <0.001(***), <0.0001(****). ns= not significant.

K387 orientation was perplexingly similar in the high and low K^+^ structures, and side-chain-reducing mutations, such as glycine, generally produced the most exaggerated external K^+^ phenotype (Supp Fig. 5). Therefore, we began by targeting the nearby W365 and swapping the native tryptophan for a phenylalanine (eliminates H-bonding ability), but the exchange did not drastically alter external K^+^ dependency of ionic currents. (Supp Fig. 2). We then turned to a bulk-reducing alanine substitution to fully remove the aromatic ring (Fig. 3b). W365A reproduced both the K387N exaggerated external K^+^ dependency and the discrimination between equimolar extracellular K^+^ and Rb^+^ without substantially affecting the voltage dependence of activation (Fig. 3b,d,e and Supp. Fig. 8). The differential effects observed between W365F (Supp. Fig. 2) and W365A (Fig. 3b) suggest that the large hydrophobic aromatic side chain at position 365 contributes to the mechanism controlling extracellular K⁺ modulation.

Moving inwards to the SF, we then targeted the pore lining, K^+^ coordinator Y376, which undergoes significant rearrangements when comparing high vs low K^+^ structures (Fig. 3a). We tested removal of the hydroxyl group with a Y376F substitution, which preserves the aromatic side chain, but removes the H-bonding ability. We observed no effect on the voltage dependence of activation (Supp Fig. 8c). However, we were surprised when our results showed this mutation recapitulated the three key phenotypes of K387N: i) exaggerated external K^+^ dependency (Fig. 3c,d), ii) the biphasic current behavior in a different time scale (Supp Fig. 9), and iii) discrimination between K^+^ vs Rb^+^ (Fig. 3c,e). That this Y376F mutation at the SF introduces the same type of ion discrimination is notable because it supports the idea that mutations of amino acid side chains along the proposed pathway may propagate conformational changes to the SF that alter interactions with permeating ions.

Together, this evidence of a SF residue mutation mimicking the outer pore K387N phenotype supports the idea of a network of residues that transmits outer pore conformational changes to the selectivity filter. As a functional consequence, the channel can adjust its macroscopic conductance according to the external ionic environment.

### 4. I369 in the pore turret reduces external K^+^ potentiation of Kv2.1 macroscopic current

The remaining residue we identified in the allosteric pathway linking the outer and inner pore was I369. I369 occupies a particularly important position immediately behind the selectivity filter in the turret region of the channel (Fig. 4a). I369 stood out in the superimposition of the high and low K^+^ Kv2.1 structures due to its markedly different side chain orientations (Fig. 4a). We decided to substitute I369 to valine, the most conserved residue at the corresponding site in Shaker and Kv1 channels (Supp Fig. 10), which produce currents that are more compliant with K^+^ driving force changes (Fig. 1c). Remarkably, the isoleucine to valine substitution did not follow the trend of the other mutations (K387x, W365A, Y376F) along the pathway that produced larger currents in 100mM K^+^ (Fig. 2,3 and Supp Fig. 5-7). Whereas WT Kv2.1 channels display similarly sized macroscopic currents in 2mM K⁺ and 100mM K^+^ (Fig. 1b,c), I369V produced larger macroscopic currents in 2mM K^+^ than in 100mM K^+^, as one would predict for currents more compliant with K^+^ driving force (Fig. 4b,c). When comparing macroscopic conductance measured from tail currents (normalized for driving force and to the maximum amplitude in 100mM K^+^*, G/G_100Kmax_*), I369V displayed a smaller conductance range between 2mM and 100mM K^+^ compared to WT (Fig. 4d). This result is consistent with a reduced ability to modulate conductance in order to amplify macroscopic currents in high K^+^.

**Figure 4.**
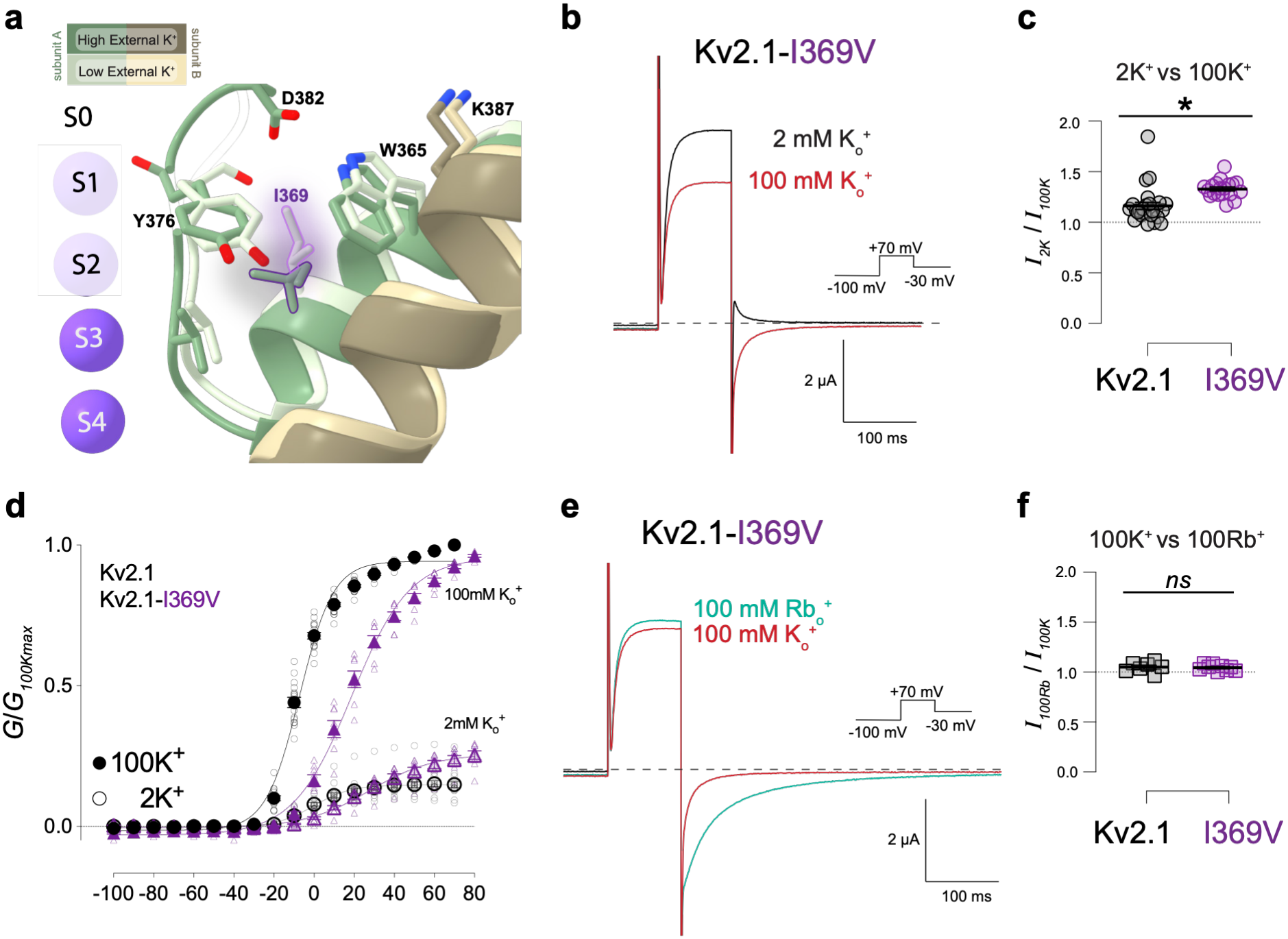
I369V, positioned behind the selectivity filter, diminishes Kv2.1 channel ability to modify macroscopic conductance as external K+ changes. **a.** Re-representation of Figure 3a highlighting residue I369 situated behind the selectivity filter that shows a drastic structural reorientation between high and low extracellular K^+^ structures. **b.** Macroscopic current traces from Kv2.1-I369V shown at +70 mV recorded in 2mM K^+^ (*black*) and 100mM K^+^ (*red*) in the same oocyte using the pulse protocol depicted. **c.** Quantification of current magnitude recorded in 2mM K^+^ normalized to the corresponding paired 100mM K^+^ recording from Kv2.1 wild-type (*black*) or Kv2.1-I369V (*purple*). Each point represents a single oocyte. Kv2.1: n= 25 N=8, I369V: n=14, N=3. Line represents mean ± SEM. Unpaired, two-tailed t-test, t=2.275, df=40.80, CI=0.0117 to 0.1966, r²=0.1126, p-value = 0.0282. **d.** Macroscopic conductance for Kv2.1 WT (*black circles*) and Kv2.1-I369V (*purple triangles*) was measured from tail currents and normalized by the driving force at extracellular 2mM (*empty symbols*) and 100mM K^+^ (*filled symbols*) following the relationship *I*=*G*\*(V_m_-E_k_), then normalized by the max current level at 100mM K^+^. Note I369V also induces a depolarized voltage dependence of activation (In 2mM K^+^: V50 Kv2.1 WT: +0.2mV ±0.5, V50 I369V: +27.5mV ±1.2, in 100mM K^+^: V50 Kv2.1 WT: −7.7mV ±0.8, V50 I369V: +18.8mV ±1.7). 2mM and 100mM K^+^ data are shown as paired recordings. Kv2.1: n= 16 N=7, I369V: n=8, N=2. Small, empty symbols represent single oocytes. Large, filled symbols represent mean ± SEM. **e.** Macroscopic current traces from Kv2.1-I369V recorded in from the same oocyte at +70mV recorded in extracellular 100mM K^+^ (*red*) or 100mM Rb^+^ (*teal*) using TEVC with the pulse protocol depicted. **f**. Quantification of current magnitude from Kv2.1 wild-type (*black*) or Kv2.1-I369V (*purple*) recorded in external 100mM Rb^+^ normalized to the corresponding paired 100mM K^+^ recording. Each point represents a single oocyte. Kv2.1: n= 7 N=2, I369V: n=9, N=3. Line represents mean ± SEM. Unpaired, two-tailed t-test, t=0.1946, df=9.31, CI=−0.0536 to 0.0451, r²=0.0040, p value = 0.8499. Grey dashed lines denote zero current. Replicates of n= cells, N= biological replicates. t= t value, df= degrees of freedom, CI=95% confidence interval, r^2^=effect size. p-value < 0.12 (ns), 0.033 (*), 0.002 (**), <0.001(***), <0.0001(****). ns= not significant.

In addition, I369V depolarizes the voltage-dependence of activation (2mM K^+^: V50 Kv2.1 +0.2mV ±0.5, V50 I369V +27.5mV ±1.2, 100mM K^+^: V50 Kv2.1 WT −7.7mV ±0.8, V50 I369V +18.8mV ±1.7 (Supp Fig. 11). This shift towards more depolarizing potentials indicates a preferred residency of the channel in the closed state. In agreement with this, we observed a new, faster component in the deactivation kinetics in 100mM K^+^ introduced by the mutation (Supp Fig. 11d). We therefore tested if inactivation contributed to this result, which seemed plausible given the fact that we observed an additional faster, non-external K^+^ dependent inactivation component during a long (20s) inactivating pulse (Supp Fig. 12). Since we found a similar shift in the V50 of steady state inactivation (2mM K^+^: V50 Kv2.1 WT −28.9mV ± 1.1, V50 I369V −3.0mV ±0.9 and in 100mM K^+^: V50 Kv2.1 WT −28.8mV ±1.5, V50 I369V −3.0mV ±0.8), we conclude the mutant is therefore responsible for the depolarizing voltage shift.

To further explore the external K^+^ dependency of macroscopic I369V currents, we returned to the Rb^+^/K^+^ substitution TEVC experiments employed throughout the paper. I369V outward macroscopic currents displayed WT-like indifference to Rb^+^ (Fig. 4e,f). Interestingly, in the inward tail currents, which are presumably carried only by Rb^+^ ions, we observe a second kinetic component that is slower than in the equimolar K^+^ condition. (Supp Fig. 11d).

Taken together, our results reveal I369 acts as a switch to control ion permeation and reshapes Kv2.1 conductance to make currents more driving-force-dependent. A subtle reduction in side-chain size (I>V) at this position fine-tunes external K⁺-dependent modulation, supporting the idea that I369 coordinates allosteric coupling of the outer pore to the central selectivity filter.

### 5. The analogous position to Kv2.1-K387 in Shaker IR changes channel response to extracellular K^+^ and speeds C-type inactivation

Throughout our investigation of this pathway in Kv2.1, we found it striking that the whole network was conserved among Kv1s and Kv2s, except for I369, which, as previously mentioned, is a valine in Shaker IR (Inactivation Removed)^51^ and all Kv1s (Supp Fig. 10). We therefore wondered if this network played a role in controlling macroscopic current size in other Shaker-like channels. This was reasonable to us because of early work in Shaker IR demonstrating external K^+^ potentiation of single-channel conductance^16^. Because several residues along this pathway are known to affect Shaker C-type inactivation and have been extensively studied^12, 24, 30, 38, 40^, we focused our experimental efforts on the role of the conserved peripheral lysine (Fig. 5a, Supp Fig. 10). We chose to test this position (Kv2.1-K387, Shaker IR-K456) in the well-characterized Shaker IR channel. We first tried to substitute K456 with the disease-causing substitution, asparagine (Fig. 2), however, we did not observe any ionic currents from that mutant in TEVC experiments (*data not shown*). We then moved to a charge reversal with glutamate because Kv2.1-K387E expressed well and recapitulated the exaggerated response to extracellular K^+^ (Supp Fig. 5-7). We were surprised yet again when substitution of Shaker IR-K456 with glutamate dramatically altered the channel, recapitulating all four observed phenotypes of Kv2.1-K387N; i) exaggerated external K^+^ dependency of macroscopic currents (Fig. 5b-d, 2b-d), ii) a slight depolarizing shift in voltage dependence of activation (Supp Fig. 13, Fig. 2e), iii) discrimination between external K^+^ and Rb^+^ (Fig. 2f-i, 5e-g), and iv) fast inactivation similar to K387N current behavior (Fig. 2b, 5c).

**Figure 5.**
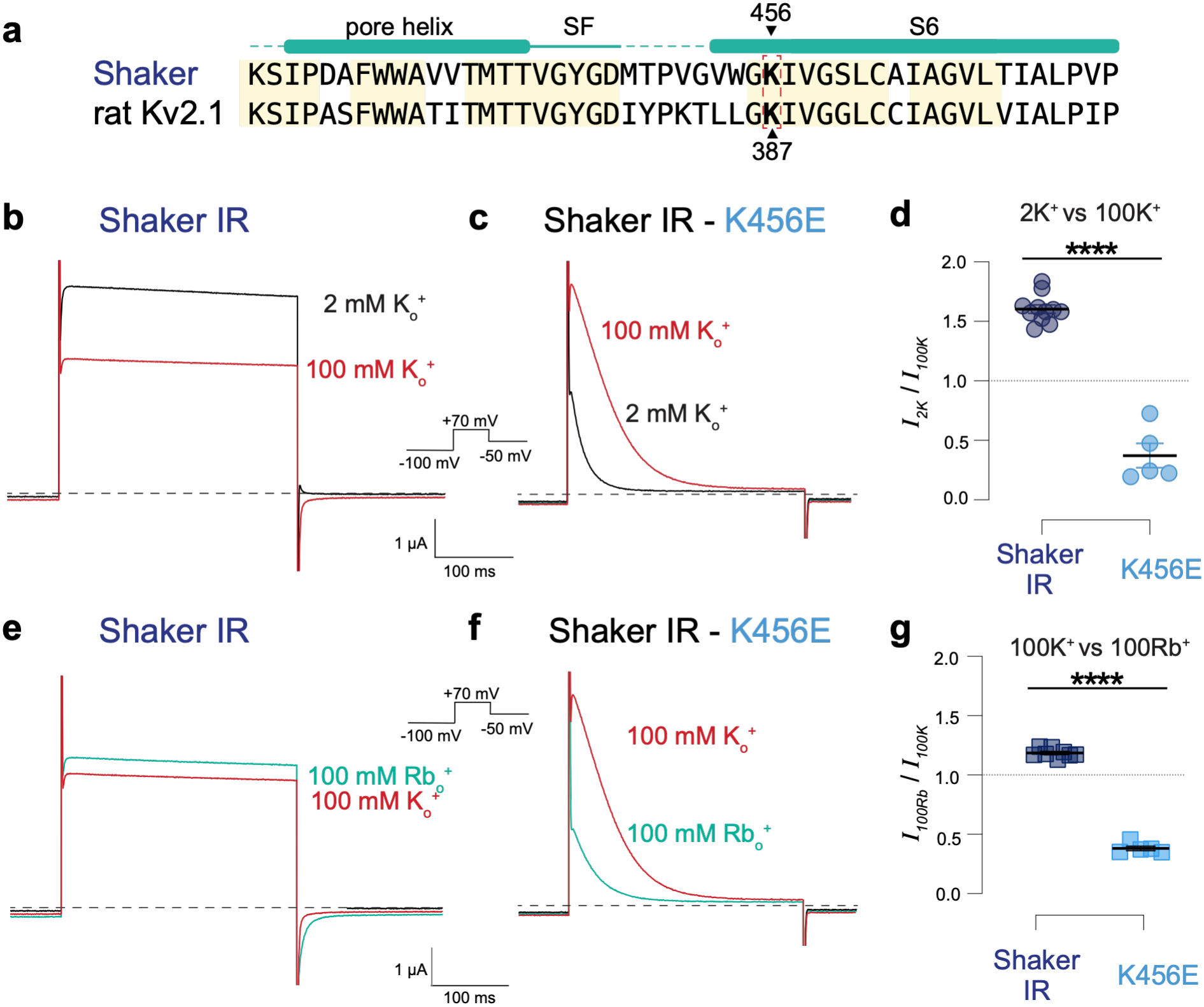
Mutating conserved K387 at the analogous position in Shaker IR (K456) produces currents with features resembling Kv2.1-K387N. **a.** Sequence alignment of Shaker (*Drosophila melanogaster*) and rat Kv2.1 (*Rattus* *norvegicus*). Yellow regions represent identity. Teal cartoons represent secondary structure features and the selectivity filter (SF). Black arrows indicate residue Kv2.1-K387 and the analogous residue conserved in Shaker, K456. **b.** Macroscopic current traces of Shaker IR and **(c)** Shaker IR-K456E evoked at +50mV in 2mM K^+^ (*black*) and 100mM K^+^ (*red*) in the same oocyte using the TEVC pulse protocol depicted. **d.** Quantification of current magnitude from Shaker IR (*dark blue*) and Shaker IR-K456E (*light blue*) recorded in 2mM K^+^ normalized to the corresponding paired 100mM K^+^. Each point represents a single oocyte. Shaker IR: n= 10, N=3, K456E: n=5, N=2. Line represents mean ± SEM. Unpaired, two-tailed t-test, t=11.28, df=5.226, CI=−1.503 to −0.951, r²=0.9605, p < 0.0001. **e.** Macroscopic current traces of Shaker IR or (**f**) Shaker IR-K456E recorded from the same oocyte at +50mV recorded in extracellular 100mM K^+^ (*red*) or 100mM Rb^+^ (*teal*) using TEVC with the pulse protocol depicted. **g.** Quantification of current magnitude from Shaker IR (*dark blue*) or Shaker IR-K456E (*light blue*) recorded in 100mM Rb^+^ normalized to the corresponding paired 100mM K^+^ recording. Each point represents a single oocyte. Shaker IR: n= 8, N=3, K456E: n=5, N=2. Line represents mean ± SEM. Unpaired, two-tailed t-test, t=34.75, df=7.515, CI=−0.8744 to −0.7644, r²=0.9938, p < 0.0001. Grey dashed lines denote zero current. Replicates of n= cells, N= biological replicates. t= t value, df= degrees of freedom, CI=95% confidence interval, r^2^=effect size. p-value < 0.12 (ns), 0.033 (*), 0.002 (**), <0.001(***), <0.0001(****). ns= not significant.

As previously discussed, Shaker IR undergoes C-type inactivation, which involves dilation of the outer pore promoted by point mutations or low extracellular K^+^. Conversely, in high extracellular K^+^, K^+^ ions bind to the uppermost sites of the SF to prevent pore dilation and compete with C-type inactivation. Therefore, we wanted to test how much the C-type inactivation mechanism contributed to the 100mM extracellular K^+^ potentiation of Shaker IR-K456E currents (Fig. 5).

To test that directly, we hypothesized that if we “subtracted” C-type inactivation by introducing the classical T449V mutation, which slows C-type inactivation^12^, we may reveal the independent effect of K^+^ modulation introduced by K456E (Fig. 6a). To our delight, the double mutant T449V-K456E did not visibly inactivate within a 1-second pulse under any ionic experimental condition tested (Fig. 6a,b). In terms of macroscopic current potentiation by 100mM K^+^, we were then left with a channel that behaved similarly to Kv2.1 (Fig. 6c).

**Figure 6.**
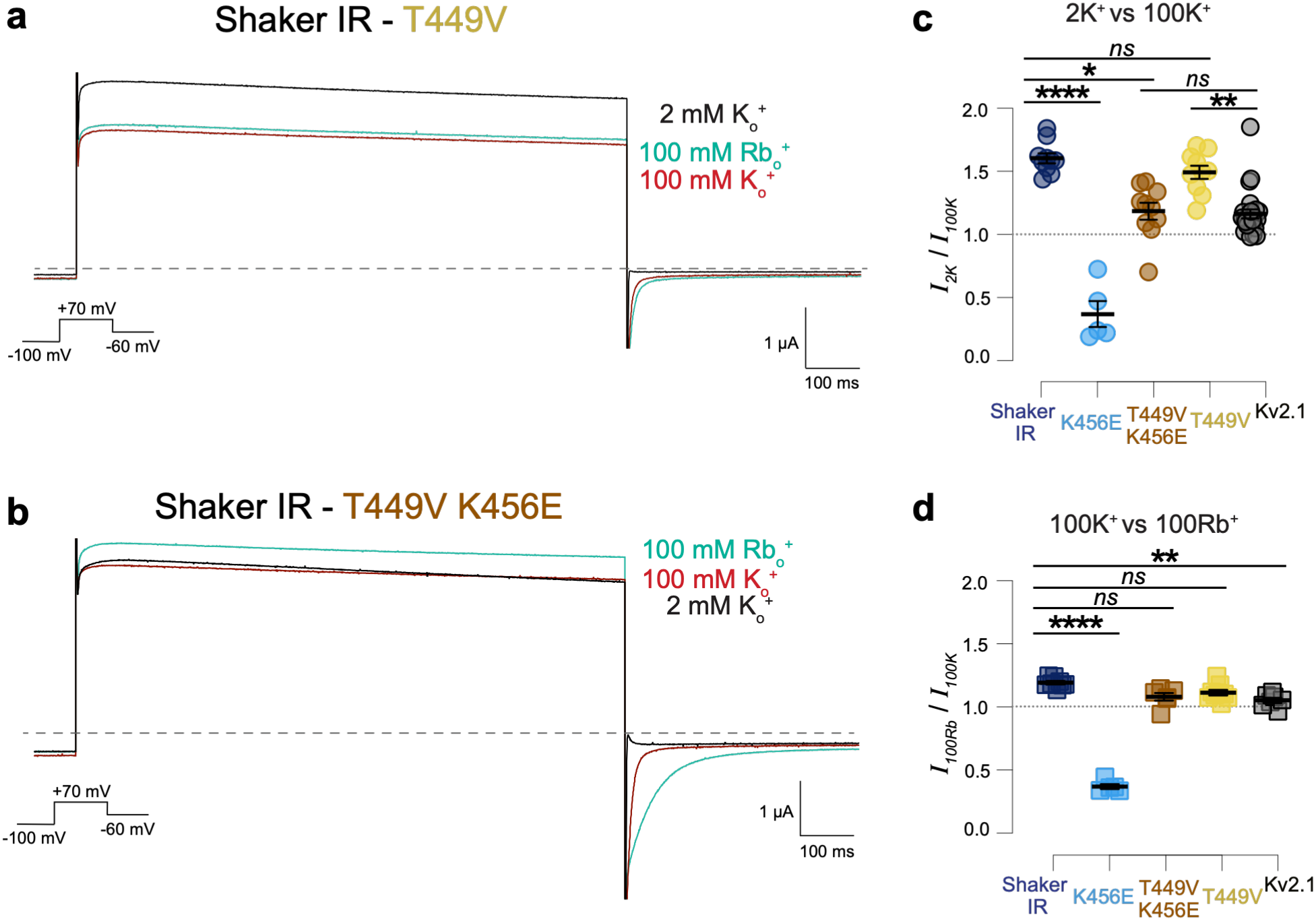
Slowing C-type inactivation with Shaker IR-T449V rescues most of the K456E current phenotype. **a.** Macroscopic current traces from Shaker IR-T449V, a classical mutation slowing C-type inactivation in Shaker, and **(b)** Shaker IR-T449V K456E evoked at +50mV in external 2mM K^+^ (*black),* 100mM K^+^(*red*), and 100mM Rb^+^ (*teal*). Currents were recorded in TEVC using the pulse protocol depicted. **c.** Quantification of current magnitude recorded in 2mM K^+^ normalized to the corresponding paired 100mM K^+^ recording from Shaker IR (*dark blue*), Shaker IR-K456E (*light blue*), Shaker IR-T449V K456E (*brown),* Shaker IR-T449V (*mustard*), and Kv2.1 (*black).* Each point represents a single oocyte. Shaker IR: n= 10, N=3, K456E: n=5, N=2, T449V K456E: n= 10, N=3, T449V: n=10, N=2, Kv2.1: n= 25, N=8. Line represents mean ± SEM. Kruskal-Wallis with Dunnett’s, df=9, adjusted p values: Shaker IR vs: K456E: p <0.0001; T449V K456E: p= 0.0178; T449V; p >0.9999, Kv2.1 vs: T449V K456E: p >0.9999; T449V: p=0.0051. **d.** Quantification of current magnitude recorded in 100mM Rb^+^ normalized to the corresponding paired 100mM K^+^ recording from Shaker IR (*dark blue*), Shaker IR-K456E (*light blue*), Shaker IR-T449V K456E (*brown),* Shaker IR-T449V (mustard), and Kv2.1 (*black)*. Each point represents a single oocyte. Shaker IR: n= 8, N=2, K456E: n=5, N=2, T449V K456E: n= 6, N=3, T449V: n=9, N=2, Kv2.1: n= 7, N=2. Lines represent mean ± SEM. Kruskal-Wallis with Dunnett’s, df=4, adjusted p values: Shaker IR vs: K456E: p <0.0001; T449V K456E: p= 0.0557; T449V; p= 0.0896; Kv2.1: p = 0.0050. Grey dashed lines denote zero current. Replicates of n= cells, N= biological replicates. df= degrees of freedom. p-value < 0.12 (ns), 0.033 (*), 0.002 (**), <0.001(***),<0.0001(****). ns= not significant.

Ion substitution had consistently proved helpful in teasing out SF changes, so we substituted extracellular K^+^ for equimolar Rb^+^ again. When comparing the inward tail currents of T449V to the double mutant T449V-K456E, we saw visibly slowed kinetics in 100mM Rb^+^, and more comparable amplitudes to the outward currents carried by K^+^ (Fig. 6a,b). The slower Rb^+^ tails are reminiscent of what has been previously reported for Shaker IR, agreeing with longer SF residency time^52^. Notably, this C-type inactivation “subtracted” double mutant removed i) fast inactivation, ii) K^+^/Rb^+^ discrimination, and iii) exaggerated current size in high 100mM external K^+^ (Fig. 5e-g and Fig. 6b,d), linking these observed K456E effects to C-type inactivation. The remaining K^+^-dependent potentiation of currents mimicking Kv2.1 (Fig. 6d) points to an independent consequence of Shaker IR-K456E alone.

Our results link the outer pore lysine (Shaker IR-K456, Kv2.1-K387) to SF stability in both Kv1 and Kv2 channels. This further supports the concept of a conserved allosteric pathway that controls the central selectivity filter from the outer pore.

## DISCUSSION

Kv2.1 produces slowly activating and sustained currents which make the channel particularly well-suited for repolarization during repetitive neuronal firing^8, 53, 54^. Its preferential localization near astrocytic contact sites further suggests a role for Kv2.1 in neuronal K⁺ homeostasis^55, 56^. Compared to the canonical Shaker-type Kv channels, Kv2.1 exhibits divergent gating behavior, producing currents that contradict the driving force (Fig. 1). By directly sensing extracellular K⁺ and potentiating conductance as the driving force declines, Kv2.1 may provide an intrinsic negative feedback mechanism that sustains repolarizing currents, limits neuronal hyperexcitability, and promotes electrical stability in a dynamic ionic environment. In this manuscript, we investigated the molecular mechanism underlying extracellular K^+^ modulation of Kv2.1 macroscopic conductance.

Previous studies of Kv2.1 demonstrated that elevated extracellular K^+^ concentrations potentiate both Kv2.1 channel conductance and Po, which contribute to increased macroscopic conductance and compensate for the reduced driving force^15, 23^. Consequently, Kv2.1 generates macroscopic currents of the same magnitude despite fluctuations in extracellular K^+^ concentration^14^. **However, the mechanisms by which the channel can ‘sense’ these environmental changes and accordingly adjust its conductance are not known.**

A plausible explanation for increased macroscopic currents as extracellular K^+^ concentrations rise could be attributed to interference with C-type inactivation in the SF’s ability to permeate ions. However, our results confirm what previous studies have shown, that is, that Kv2.1 does not undergo C-type inactivation^31^ (Fig.1 and Supp. Fig.2,3) as described for Shaker- Kv1 channels ^12, 22, 24, 27, 30, 38–40, 51, 52, 57–59^. Therefore, we concluded another molecular mechanism must be responsible.

We leveraged an epileptic encephalopathy mutation^41^ (human Kv2.1-K391N, K387N in the rat isoform) that shows an enhanced sensitivity to extracellular K^+^ and produced currents that went against what is predicted by driving force (Fig. 1). Subsequently, we unveiled a previously unrecognized network of residues linking the peripheral K387 to the SF, which regulates permeation through a pathway including W365, I369, and Y376. Mutations at these positions modified the response of Kv2.1 conductance to extracellular K⁺, with I369V notably reversing the direction of this modulation towards driving force compliance.

### The unique properties of K387N are unclear

The asparagine substitution at the K387 position in Kv2.1 (K387N) reverses the effect of driving force on the channel by increasing the macroscopic conductance (*G*) with concomitant decreases in driving force (Fig. 2). However, from our results (Fig. 2 and Supp. Fig. 5-7), it is not evident what makes asparagine produce the uniquely rapid biphasic current. Asparagine combines a short side chain with a polar, uncharged amide group. We could imagine that glutamine, which contains the same amide group but has a longer side chain, could be a good substitute; however, it does not reproduce the biphasic phenotype (Supp. Fig. 5). Thus, the asparagine effect may depend on the precise position and geometry of H-bonding or a cation-pi interaction with neighboring W365, rather than on polarity or amide chemistry alone. Only side-chain volume showed a tendency for a correlation (Supp. Fig. 5b), suggesting to us that side-chain interactions propagate conformational changes throughout the whole outer pore. Thus, such interactions may determine the functional response to the changes in K^+^ involving rearrangements in the SF. In fact, the cryo-EM structures solved in low- K^+^ show a global channel expansion^26^, suggesting that there is flexibility throughout the outer pore allowing changes around the SF. These, however, remain hypotheses, and substitution data alone cannot establish the precise molecular interactions responsible for the K387N phenotype. The residues we identified in this pathway likely represent part of a broader allosteric network that coordinates structural rearrangements throughout the channel. Additionally, we cannot exclude contributions from additional modulatory factors, including interactions with surrounding membrane lipids, as observed in Kv7s and K2Ps^60–64^.

### I369 uniquely tunes ion permeation in Kv2.1

Amongst all the mutations we made in this newly described allosteric pathway, I369V was notable as it did not follow the trend of the others (K387x, W365A, Y376F) in which macroscopic currents were larger in high extracellular K⁺ (Fig. 2,3 and Supp Fig. 4). Instead, I369V reversed the direction of the external K^+^ effect on channel conductance, producing larger macroscopic currents in 2mM K^+^ than in 100mM K^+^, resulting in a channel that complies more with driving force as Nernst predicts (Fig. 1a,b,4b,c). The change from isoleucine to valine is not drastic since it removes only a methylene group and preserves the hydrophobic nature of the amino acid, yet, it tunes K^+^ dependency of the macroscopic currents without introducing the changes that prompt discrimination of outward currents between Rb^+^ and K^+^. Our results suggest that this residue positioned behind the SF is a critical determinant of ion permeation, in agreement with previous hydrophobic substitutions at this position, including I369L, which displayed prolonged single-channel burst duration in higher external K^+^ ^34–36^.

We also noticed that (Fig. 1c,4) I369V introduced a faster kinetic component to inactivation, in line with what has been shown for I369L, which was approximately an order of magnitude faster than the slower component identified in Kv2.1-WT (Supp Fig. 12). Additionally, we also observed that I369V introduced a faster kinetic component to deactivation that preceded a second component comparable to Kv2.1-WT deactivation (Supp. Fig. 11). External Rb^+^ substitution markedly slowed the decay of both components, in contrast to a slight prolongation in the Kv2.1-WT channel. We commented previously that Shaker, hosting a valine at this position, also exhibits delayed deactivation in Rb^+^ conditions (Fig. 1f-I and Fig. 5e-g). Thus, this valine substitution makes this channel more Shaker-like in several aspects.

### Selectivity filter stabilization by extracellular K^+^

When speculating on how the I369V substitution modified Kv2.1 K^+^ dependency, we hypothesized that the reduced side chain volume introduced more space behind the SF (Fig. 4). Within the context of our proposed pathway, we envision a mechanism where the I369 side chain links the outer pore (residues K387-W365) to the SF through hydrophobic interactions with the Y376 aromatic ring. This interaction may structurally support the SF, such that a side-chain size-reducing valine diminishes that stabilization and disrupts the S1 K^+^ binding site that is coordinated by the Y376 carbonyl group (Fig. 4). Consequently, this increased space behind the upper K^+^ binding sites S1 and S2 modifies SF flexibility and the SF conformational changes that modify ionic conductance.

When considering this model, we relied heavily on the collective structural and functional knowledge of K^+^ channel SF conformations regulating K^+^ permeation properties, including selectivity and ion conduction ^12, 22, 24, 27, 30, 34–36, 38–40, 46, 47, 51, 52, 57–59, 65–67^. Amongst K^+^ channels, K^+^ ions bound in the SF behave as structural components by coordinating the oxygen atoms of the carbonyl groups of SF-lining residues to stabilize the SF conducting conformations. Conversely, in low K^+^ environments, K^+^ channels adopt multiple diverse conformations from outer pore dilation (C-type inactivation)^24, 25, 27–29^ and constriction^68–71^ to tunnel collapse^72^. We imagine that the subtle differences in tertiary and quaternary structure which are unique to every ion channel family may be responsible for the range of observed functional consequences.

Re-examination of Kv2.1 cryo-EM structures revealed that, at low K⁺, only two ion-binding sites (S3 and S4) remain intact and occupied^26^, whereas all four sites appear occupied at high K⁺ (Supp. Video 1,2). Together with our functional data, these observations show that extracellular K⁺ in Kv2.1 also stabilizes the outer SF to promote efficient conduction. Although I369V did not exhibit K⁺/Rb⁺ discrimination, suggesting limited disruption of SF architecture, its ability to potentiate conductance at high K⁺ was impaired. We propose that the smaller valine side chain provides less structural support behind the SF, increasing its flexibility and compromising ion coordination. Conversely, I369 confers structural rigidity that favors K⁺-dependent stabilization of conducting configurations, enabling Kv2.1 to compensate for reductions in driving force through conductance potentiation.

### Ion permeation through Kv2.1 pore displays asymmetry

Consistent with an asymmetric conducting pore, WT Kv2.1 and its mutants exhibited unequal inward and outward K⁺ currents. This was particularly evident in 100mM K⁺ (Eₖ ≈0 mV), where currents at +50 mV and −50 mV differed in magnitude despite equal and opposite driving forces. This asymmetry may arise from distinct ion-binding and unbinding kinetics at the inner and outer SF sites^73–75^, differences in vestibule geometry, or outer pore surface charges that shape local ion concentrations^36, 76^. The smaller outward currents observed in 100Rb⁺ versus 100K⁺ for Kv2.1-K387N, W365A, and Y376F may reflect increased Rb⁺ affinity and prolonged residence within the SF, hindering outward K⁺ conduction. In contrast, I369V exhibits a Shaker-like response, with comparable outward currents and slower tail kinetics in Rb⁺ (Figs. 5E, 4E). The larger inward I369V tails in Rb⁺ may reflect increased SF flexibility, favoring coordination of the larger Rb⁺ ion. Although these mechanisms remain to be tested, they are consistent with the established role of extracellular cations in stabilizing SF configurations with distinct conducting properties and may contribute to direction-dependent conductance in Kv2.1.

### Potential conservation of allosteric pathway that mediates external K^+^ potentiation

A key feature of the I369V mutation was the divergent nature of isoleucine in Kv2s compared to Shaker and Kv1s (Supp. Fig.10). Considering Shaker contains a native valine at this position and exhibits a decreased ability to amplify conductance in high K^+^ compared to Kv2.1 (Fig. 1c), this valine may contribute to the heightened SF flexibility that permits the structural rearrangements of the outer pore involved in C-type inactivation. In agreement with a role for this valine linking the outer pore and the SF, our Shaker IR-K456E results showed accelerated C-type inactivation (Fig. 5) despite its peripheral location and the mutation not directly breaking any known, critical H-bonds (W434-D447, Y445-T439)^40^. Therefore, we concluded that K456E likely speeds C-type inactivation by disrupting these H-bonds indirectly. We are confident that we are altering C-type inactivation as we see the functional hallmarks including i) K^+^ dependency of inactivation (Fig. 5c) and ii) T449V slowing K456E-induced fast inactivation. To us, this is a clear indication that K456E controls the architecture of the outer pore. Functionally, this may help to explain why K456E outward K^+^ currents discriminate between the extracellular presence of the highly similar K^+^ and Rb^+^ ions, while Shaker IR does not (Fig. 5e,f).

In conclusion, this work offers a mechanistic explanation for a mystery of Kv2.1 behavior that fits nicely within the current landscape encompassing K^+^ channel knowledge. Our experimental insights demonstrate that extracellular K^+^ ion sensitivity in Kv2.1 emerges from an outer pore-SF structural network. Kv2.1 converts extracellular ion occupancy into modified ion conduction through an allosteric network surrounding the selectivity filter.

## METHODS

### cDNA Constructs

The full-length rat Kv2.1 channel in pBlueScript and the Shaker Kv channel in pGEM-HE were both gifts of Dr. Kenton Swartz (NIH-NINDS). The Shaker channel contains a deletion of residues 6-46 to remove fast N-type inactivation. Mutagenesis was performed using the *Q5* Site-Directed Mutagenesis Kit (NEB) and DNA sequences of all constructs were confirmed by nanopore DNA sequencing. cRNA was synthesized using the T7 mMessage mMachine Kit after linearizing the cDNA with an appropriate restriction enzyme.

### Electrophysiological Recordings

All channel constructs were expressed in Xenopus laevis oocytes purchased from Xenoocyte (Dexter, MI). Oocytes were incubated with agitation for 40-60 minutes at room temperature (∼22-23’C) in a solution containing (in mM): NaCl(82.5), KCl (2.5), MgCl2 (1), HEPES (5), and pH 7.6 with NaOH and collagenase Type II (2 mg ml−1; Worthington Biochemical). Defolliculated oocytes were injected with 50nL of cRNA for each construct and incubated at 17°C in a solution containing in (mM): NaCl (96), KCl (2), MgCl2 (1), CaCl2 (1.8), HEPES (5), pH 7.6 (with NaOH), and gentamicin (50 mg ml−1; GIBCO-BRL) for 1-6 days before electrophysiological recording.

Oocyte membrane voltage was controlled using an Axoclamp 900A two-electrode voltage clamp (Axon Instruments). Data were low-pass filtered at 5 kHz, high-pass filtered at 1 kHz, and digitized at 1-10kHz using pClamp software (Molecular Devices) and a Digidata 1550B (Axon Instruments). Microelectrode resistances ranged from 0.2-0.6 MΩ filled with 3 M KCl. Oocytes were recorded in 150 µL chambers that were continuously perfused with extracellular solutions containing, in mM: XCl (100), MgCl2 (1), CaCl2 (.3), HEPES (5), and pH 7.6 with tris base. For low and high external K^+^ solutions, concentrations were KCl (2) NaCl (98), or KCl (100) NaCl (0), respectively. All experiments were performed with continuously flowing solution at room temperature (∼22-23°C).

Leak currents were subtracted for tail current measurements by deducting the current value at the end of the tail pulse from the tail current for each individual trace. For step currents, if leak persisted, in most instances the current leak component was subtracted as follows: upon plotting the I-V relation for each trace, a linear fit was made to the first four most negative voltage steps, then subtracted from the individual I-V curve. Where indicated, a P/-4 leak subtraction protocol^77^was used. In recordings where long pulses were applied to study slow inactivation, no leak correction was applied.

Macroscopic conductance, *G,* was obtained from tail currents measured after the capacitive transient had settled. Leak conductance was arithmetically subtracted from tail current amplitude by deducting the end of the tail pulse; then, to obtain *G*, leak-subtracted currents were normalized for driving force using the equation:

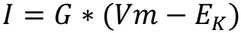

where the value used for E_k_ was calculated using the Nernst equation:

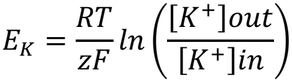

where R is the gas constant, T is temperature in Kelvin, F is the Faraday constant, [X_out_] was the mM concentration contained in the extracellular recording solution and [X_in_] in was assumed to be 100mM.

I/I_max_ values were obtained from steady-state currents in most instances, or from peak values for faster inactivating currents, such as K387N. For *I/I*_max100K_ and *G/G*_max100K_ values, leak-subtracted current amplitudes were normalized to the maximum value of the paired recording made in 100K external recording solution.

Time constants of inactivation and deactivation were obtained by fitting a single or double exponential to the decay of currents using the following equation:

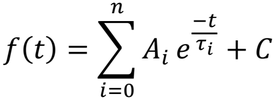

where A is the amplitude, t is the time constant.

The Boltzmann equation was fit to either G-V relations to obtain V1/2 (half-activation voltage), or to h_∞_ curves (half-inactivation voltage) according to:

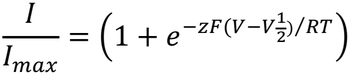

where *I*/*I*_max_ is the fractional activation of tail currents for G-V relationships, or measured currents (*I*) in P3 divided by those of P1 for steady-state inactivation relations, *z* is the equivalent charge, V1/2 is the half-activation voltage, *F* is the Faraday constant, *R* is the universal gas constant, and *T* is temperature in Kelvin.

### Structural Visualization

All structural models were rendered using ChimeraX^78^ and the corresponding PDB IDs and reported resolutions were noted.

### Statistical Analysis

All analyses and statistics of electrophysiological data were done using GraphPad Prism 11.1.0. Welch’s t-tests were used without assuming equal variance between groups and were all unpaired and two-tailed. All multiple comparisons were Kruskal-Wallis nonparametric analysis of group mean ranks test with Dunnett’s correction for multiple comparisons. Normality was assumed for all tests. Test statistics with 95% confidence intervals (CI), effect sizes (r^2^), degrees of freedom (df), p values, and adjusted p values were noted in figure legends where appropriate. For all tests, alpha = 0.05, p value < 0.12 (ns), 0.033 (*), 0.002 (**), <0.001(***), <0.0001(****), ns= not significant.

### Sample size

Electrophysiological sample sizes were not determined using statistical methods. Individual measurements were empirically compared with population data until a statistical effect or non-effect was consistently observed. In most cases, it was possible to pair observations across extracellular K^+^ concentrations in the same oocyte, and denoted where conditions were paired. n values represent the total number of oocytes studied from N number of different biological replicates (frogs).

### Data exclusions

Individual oocytes were excluded if initial leak currents evoked by holding voltages exceeded 0.5 µA, currents observed in all extracellular recording solutions were < 0.5 µA, which made it difficult to distinguish from currents generated by endogenously expressed channels, or if tail currents exhibited a linear or negative slope conductance that resulted in voltage errors, as seen occasionally in the high K^+^ condition due to large inward driving force for K^+^.

## Acknowledgements

We thank Tsg-Hui (Helena) Chang and Kenton Swartz (NINDS-NIH) for their invaluable logistical help to this project, Dr. Michael Tamkun (Colorado State University), the members of the Fernandez-Mariño laboratory, and the Department of Physiology and Biophysics of CU Anschutz School of Medicine for helpful discussions. This research was supported in part by the NIH T32 training grant assigned to DH (1T32GM158468-01) through the Pharmacology and Molecular Medicine graduate program, NIH R25 assigned to DH (R25NS138037) through the NeuroASCENT program, and by startup funds from the University of Colorado-Anschutz Medical School to AIFM.

## Author contributions

Conceptualization: DH, AIFM

Methodology: DH, MH, AIFM

Investigation: DH, MH, AIFM

Visualization: DH, AIFM

Funding acquisition: DH, AIFM

Project administration: AIFM

Supervision: AIFM

Writing-original draft DH, AIFM

Writing-review & editing: DH, AIFM

## Data availability

source data will be provided with this paper.

## BIBLIOGRAPHY

1. Hille B. Ion channels of excitable membranes: Sinauer Associates, Inc., Sunderland, Massachusetts, USA; 2001 2001.

2. Gonzalez C, Baez-Nieto D, Valencia I, Oyarzun I, Rojas P, Naranjo D, Latorre R. K(+) channels: function-structural overview. Compr Physiol. 2012;2(3):2087–149. doi: 10.1002/cphy.c110047. PubMed PMID: 23723034.

3. Yu SP. Regulation and critical role of potassium homeostasis in apoptosis. Prog Neurobiol. 2003;70(4):363–86. doi: 10.1016/s0301-0082(03)00090-x. PubMed PMID: 12963093.

4. Grandi E, Sanguinetti MC, Bartos DC, Bers DM, Chen-Izu Y, Chiamvimonvat N, Colecraft HM, Delisle BP, Heijman J, Navedo MF, Noskov S, Proenza C, Vandenberg JI, Yarov-Yarovoy V. Potassium channels in the heart: structure, function and regulation. J Physiol. 2017;595(7):2209–28. Epub 20161113. doi: 10.1113/JP272864. PubMed PMID: 27861921; PMCID: PMC5374109.

5. Wulff H, Castle NA, Pardo LA. Voltage-gated potassium channels as therapeutic targets. Nat Rev Drug Discov. 2009;8(12):982–1001. doi: 10.1038/nrd2983. PubMed PMID: 19949402; PMCID: PMC2790170.

6. Cerda O, Trimmer JS. Analysis and functional implications of phosphorylation of neuronal voltage-gated potassium channels. Neurosci Lett. 2010;486(2):60–7. Epub 20100630. doi: 10.1016/j.neulet.2010.06.064. PubMed PMID: 20600597; PMCID: PMC3365921.

7. Feske S, Wulff H, Skolnik EY. Ion channels in innate and adaptive immunity. Annu Rev Immunol. 2015;33:291–353. doi: 10.1146/annurev-immunol-032414-112212. PubMed PMID: 25861976; PMCID: PMC4822408.

8. Liu PW, Bean BP. Kv2 channel regulation of action potential repolarization and firing patterns in superior cervical ganglion neurons and hippocampal CA1 pyramidal neurons. J Neurosci. 2014;34(14):4991–5002. doi: 10.1523/JNEUROSCI.1925-13.2014. PubMed PMID: 24695716; PMCID: PMC3972724.

9. Rasmussen R, Nicholas E, Petersen NC, Dietz AG, Xu Q, Sun Q, Nedergaard M. Cortex-wide Changes in Extracellular Potassium Ions Parallel Brain State Transitions in Awake Behaving Mice. Cell Rep. 2019;28(5):1182–94 e4. doi: 10.1016/j.celrep.2019.06.082. PubMed PMID: 31365863; PMCID: PMC6790006.

10. Rasmussen R, O’Donnell J, Ding F, Nedergaard M. Interstitial ions: A key regulator of state-dependent neural activity? Prog Neurobiol. 2020;193:101802. Epub 20200513. doi: 10.1016/j.pneurobio.2020.101802. PubMed PMID: 32413398; PMCID: PMC7331944.

11. Costa PF, Emilio MG, Fernandes PL, Ferreira HG, Ferreira KG. Determination of ionic permeability coefficients of the plasma membrane of Xenopus laevis oocytes under voltage clamp. J Physiol. 1989;413:199–211. doi: 10.1113/jphysiol.1989.sp017649. PubMed PMID: 2600847; PMCID: PMC1189096.

12. Lopez-Barneo J, Hoshi T, Heinemann SH, Aldrich RW. Effects of external cations and mutations in the pore region on C-type inactivation of Shaker potassium channels. Recept Channels. 1993;1(1):61–71. PubMed PMID: 8081712.

13. Hodgkin AL, Huxley AF. A quantitative description of membrane current and its application to conduction and excitation in nerve. J Physiol. 1952;117(4):500–44. doi: 10.1113/jphysiol.1952.sp004764. PubMed PMID: 12991237; PMCID: PMC1392413.

14. Andalib P, Wood MJ, Korn SJ. Control of outer vestibule dynamics and current magnitude in the Kv2.1 potassium channel. J Gen Physiol. 2002;120(5):739–55. doi: 10.1085/jgp.20028639. PubMed PMID: 12407083; PMCID: PMC2229558.

15. Trapani JG, Andalib P, Consiglio JF, Korn SJ. Control of single channel conductance in the outer vestibule of the Kv2.1 potassium channel. J Gen Physiol. 2006;128(2):231–46. doi: 10.1085/jgp.200509465. PubMed PMID: 16880266; PMCID: PMC2151531.

16. Heginbotham L, MacKinnon R. Conduction properties of the cloned Shaker K+ channel. Biophys J. 1993;65(5):2089–96. doi: 10.1016/S0006-3495(93)81244-X. PubMed PMID: 8298038; PMCID: PMC1225944.

17. Zheng J, Sigworth FJ. Selectivity changes during activation of mutant Shaker potassium channels. J Gen Physiol. 1997;110(2):101–17. doi: 10.1085/jgp.110.2.101. PubMed PMID: 9236204; PMCID: PMC2233792.

18. Morais-Cabral JH, Zhou Y, MacKinnon R. Energetic optimization of ion conduction rate by the K+ selectivity filter. Nature. 2001;414(6859):37–42. doi: 10.1038/35102000. PubMed PMID: 11689935.

19. Zhou Y, MacKinnon R. The occupancy of ions in the K+ selectivity filter: charge balance and coupling of ion binding to a protein conformational change underlie high conduction rates. J Mol Biol. 2003;333(5):965–75. doi: 10.1016/j.jmb.2003.09.022. PubMed PMID: 14583193.

20. Lee SJ, Schillings J, de Vries R, Matamoros M, de Groot BL, Nichols CG. From Selective Permeation to Physiology in Potassium Channels. Function (Oxf). 2025;6(6). doi: 10.1093/function/zqaf050. PubMed PMID: 41172239; PMCID: PMC12658365.

21. Naranjo D, Moldenhauer H, Pincuntureo M, Diaz-Franulic I. Pore size matters for potassium channel conductance. J Gen Physiol. 2016;148(4):277–91. Epub 20160912. doi: 10.1085/jgp.201611625. PubMed PMID: 27619418; PMCID: PMC5037345.

22. Levy DI, Deutsch C. Recovery from C-type inactivation is modulated by extracellular potassium. Biophys J. 1996;70(2):798–805. doi: 10.1016/S0006-3495(96)79619-4. PubMed PMID: 8789096; PMCID: PMC1224979.

23. Wood MJ, Korn SJ. Two mechanisms of K(+)-dependent potentiation in Kv2.1 potassium channels. Biophys J. 2000;79(5):2535–46. doi: 10.1016/S0006-3495(00)76494-0. PubMed PMID: 11053128; PMCID: PMC1301136.

24. Tan XF, Bae C, Stix R, Fernandez-Marino AI, Huffer K, Chang TH, Jiang J, Faraldo-Gomez JD, Swartz KJ. Structure of the Shaker Kv channel and mechanism of slow C-type inactivation. Sci Adv. 2022;8(11):eabm7814. Epub 20220318. doi: 10.1126/sciadv.abm7814. PubMed PMID: 35302848; PMCID: PMC8932672.

25. Selvakumar P, Fernandez-Marino AI, Khanra N, He C, Paquette AJ, Wang B, Huang R, Smider VV, Rice WJ, Swartz KJ, Meyerson JR. Structures of the T cell potassium channel Kv1.3 with immunoglobulin modulators. Nat Commun. 2022;13(1):3854. Epub 20220704. doi: 10.1038/s41467-022-31285-5. PubMed PMID: 35788586; PMCID: PMC9253088.

26. Mandala VS, MacKinnon R. Electric field-induced pore constriction in the human K(v)2.1 channel. Proc Natl Acad Sci U S A. 2025;122(20):e2426744122. Epub 20250514. doi: 10.1073/pnas.2426744122. PubMed PMID: 40366685; PMCID: PMC12107148.

27. Stix R, Tan XF, Bae C, Fernandez-Marino AI, Swartz KJ, Faraldo-Gomez JD. Eukaryotic Kv channel Shaker inactivates through selectivity filter dilation rather than collapse. Sci Adv. 2023;9(49):eadj5539. Epub 20231208. doi: 10.1126/sciadv.adj5539. PubMed PMID: 38064553; PMCID: PMC10708196.

28. Wu Y, Yan Y, Yang Y, Bian S, Rivetta A, Allen K, Sigworth FJ. CryoEM structures of Kv1.2 potassium channels, conducting and non-conducting. Elife. 2025;12. Epub 20250213. doi: 10.7554/eLife.89459. PubMed PMID: 39945513; PMCID: PMC11825129.

29. Reddi R, Matulef K, Riederer EA, Whorton MR, Valiyaveetil FI. Structural basis for C-type inactivation in a Shaker family voltage-gated K(+) channel. Sci Adv. 2022;8(16):eabm8804. Epub 20220422. doi: 10.1126/sciadv.abm8804. PubMed PMID: 35452285; PMCID: PMC9032944.

30. Perozo E, MacKinnon R, Bezanilla F, Stefani E. Gating currents from a nonconducting mutant reveal open-closed conformations in Shaker K+ channels. Neuron. 1993;11(2):353–8. doi: 10.1016/0896-6273(93)90190-3. PubMed PMID: 8352943.

31. Fernandez-Marino AI, Tan XF, Bae C, Huffer K, Jiang J, Swartz KJ. Inactivation of the Kv2.1 channel through electromechanical coupling. Nature. 2023;622(7982):410–7. Epub 20230927. doi: 10.1038/s41586-023-06582-8. PubMed PMID: 37758949; PMCID: PMC10567553.

32. Jamieson Q, Jones SW. Role of outer-pore residue Y380 in U-type inactivation of KV2.1 channels. J Membr Biol. 2013;246(8):633–45. Epub 20130628. doi: 10.1007/s00232-013-9577-0. PubMed PMID: 23811821.

33. Zhang Y, Zhang X, Liu C, Hu C. Regulation of K(+) Conductance by a Hydrogen Bond in Kv2.1, Kv2.2, and Kv1.2 Channels. Membranes (Basel). 2021;11(3). Epub 20210309. doi: 10.3390/membranes11030190. PubMed PMID: 33803465; PMCID: PMC8001480.

34. De Biasi M, Drewe JA, Kirsch GE, Brown AM. Histidine substitution identifies a surface position and confers Cs+ selectivity on a K+ pore. Biophys J. 1993;65(3):1235–42. doi: 10.1016/S0006-3495(93)81154-8. PubMed PMID: 8241404; PMCID: PMC1225843.

35. De Biasi M, Hartmann HA, Drewe JA, Taglialatela M, Brown AM, Kirsch GE. Inactivation determined by a single site in K+ pores. Pflugers Arch. 1993;422(4):354–63. doi: 10.1007/BF00374291. PubMed PMID: 8437886.

36. Kirsch GE, Drewe JA, Hartmann HA, Taglialatela M, de Biasi M, Brown AM, Joho RH. Differences between the deep pores of K+ channels determined by an interacting pair of nonpolar amino acids. Neuron. 1992;8(3):499–505. doi: 10.1016/0896-6273(92)90278-l. PubMed PMID: 1550675.

37. Klemic KG, Shieh CC, Kirsch GE, Jones SW. Inactivation of Kv2.1 potassium channels. Biophys J. 1998;74(4):1779–89. doi: 10.1016/S0006-3495(98)77888-9. PubMed PMID: 9545040; PMCID: PMC1299522.

38. Yang Y, Yan Y, Sigworth FJ. How does the W434F mutation block current in Shaker potassium channels? J Gen Physiol. 1997;109(6):779–89. doi: 10.1085/jgp.109.6.779. PubMed PMID: 9222903; PMCID: PMC2217041.

39. Kubota T, Correa AM, Bezanilla F. Mechanism of functional interaction between potassium channel Kv1.3 and sodium channel NavBeta1 subunit. Sci Rep. 2017;7:45310. Epub 20170328. doi: 10.1038/srep45310. PubMed PMID: 28349975; PMCID: PMC5368567.

40. Pless SA, Galpin JD, Niciforovic AP, Kurata HT, Ahern CA. Hydrogen bonds as molecular timers for slow inactivation in voltage-gated potassium channels. Elife. 2013;2:e01289. Epub 20131210. doi: 10.7554/eLife.01289. PubMed PMID: 24327560; PMCID: PMC3852034.

41. de Kovel CGF, Syrbe S, Brilstra EH, Verbeek N, Kerr B, Dubbs H, Bayat A, Desai S, Naidu S, Srivastava S, Cagaylan H, Yis U, Saunders C, Rook M, Plugge S, Muhle H, Afawi Z, Klein KM, Jayaraman V, Rajagopalan R, Goldberg E, Marsh E, Kessler S, Bergqvist C, Conlin LK, Krok BL, Thiffault I, Pendziwiat M, Helbig I, Polster T, Borggraefe I, Lemke JR, van den Boogaardt MJ, Moller RS, Koeleman BPC. Neurodevelopmental Disorders Caused by De Novo Variants in KCNB1 Genotypes and Phenotypes. JAMA Neurol. 2017;74(10):1228–36. doi: 10.1001/jamaneurol.2017.1714. PubMed PMID: 28806457; PMCID: PMC5710242.

42. Starkus JG, Kuschel L, Rayner MD, Heinemann SH. Ion conduction through C-type inactivated Shaker channels. J Gen Physiol. 1997;110(5):539–50. doi: 10.1085/jgp.110.5.539. PubMed PMID: 9348326; PMCID: PMC2229384.

43. Kiss L, LoTurco J, Korn SJ. Contribution of the selectivity filter to inactivation in potassium channels. Biophys J. 1999;76(1 Pt 1):253–63. doi: 10.1016/S0006-3495(99)77194-8. PubMed PMID: 9876139; PMCID: PMC1302516.

44. Tilegenova C, Cortes DM, Cuello LG. Hysteresis of KcsA potassium channel’s activation- deactivation gating is caused by structural changes at the channel’s selectivity filter. Proc Natl Acad Sci U S A. 2017;114(12):3234–9. Epub 20170306. doi: 10.1073/pnas.1618101114. PubMed PMID: 28265056; PMCID: PMC5373385.

45. Hendriks K, Oster C, Lange A. Structural Plasticity of the Selectivity Filter in Cation Channels. Front Physiol. 2021;12:792958. Epub 20211207. doi: 10.3389/fphys.2021.792958. PubMed PMID: 34950061; PMCID: PMC8689586.

46. Matamoros M, Ng XW, Brettmann JB, Piston DW, Nichols CG. Conformational plasticity of NaK2K and TREK2 potassium channel selectivity filters. Nat Commun. 2023;14(1):89. Epub 20230106. doi: 10.1038/s41467-022-35756-7. PubMed PMID: 36609575; PMCID: PMC9822992.

47. Wang S, Lee SJ, Maksaev G, Fang X, Zuo C, Nichols CG. Potassium channel selectivity filter dynamics revealed by single-molecule FRET. Nat Chem Biol. 2019;15(4):377–83. Epub 20190304. doi: 10.1038/s41589-019-0240-7. PubMed PMID: 30833778; PMCID: PMC6430689.

48. Diaz-Franulic I, Sepulveda RV, Navarro-Quezada N, Gonzalez-Nilo F, Naranjo D. Pore dimensions and the role of occupancy in unitary conductance of Shaker K channels. J Gen Physiol. 2015;146(2):133–46. doi: 10.1085/jgp.201411353. PubMed PMID: 26216859; PMCID: PMC4516780.

49. Lacroix JJ, Hyde HC, Campos FV, Bezanilla F. Moving gating charges through the gating pore in a Kv channel voltage sensor. Proc Natl Acad Sci U S A. 2014;111(19):E1950–9. Epub 20140429. doi: 10.1073/pnas.1406161111. PubMed PMID: 24782544; PMCID: PMC4024920.

50. Nakajo K, Kubo Y. Steric hindrance between S4 and S5 of the KCNQ1/KCNE1 channel hampers pore opening. Nat Commun. 2014;5:4100. Epub 20140612. doi: 10.1038/ncomms5100. PubMed PMID: 24920132.

51. Hoshi T, Zagotta WN, Aldrich RW. Two types of inactivation in Shaker K+ channels: effects of alterations in the carboxy-terminal region. Neuron. 1991;7(4):547–56. doi: 10.1016/0896-6273(91)90367-9. PubMed PMID: 1931050.

52. Zagotta WN, Hoshi T, Dittman J, Aldrich RW. Shaker potassium channel gating. II: Transitions in the activation pathway. J Gen Physiol. 1994;103(2):279–319. doi: 10.1085/jgp.103.2.279. PubMed PMID: 8189207; PMCID: PMC2216838.

53. Du J, Haak LL, Phillips-Tansey E, Russell JT, McBain CJ. Frequency-dependent regulation of rat hippocampal somato-dendritic excitability by the K+ channel subunit Kv2.1. J Physiol. 2000;522 Pt 1(Pt 1):19–31. doi: 10.1111/j.1469-7793.2000.t01-2-00019.xm. PubMed PMID: 10618149; PMCID: PMC2269745.

54. Guan D, Armstrong WE, Foehring RC. Kv2 channels regulate firing rate in pyramidal neurons from rat sensorimotor cortex. J Physiol. 2013;591(19):4807–25. Epub 20130722. doi: 10.1113/jphysiol.2013.257253. PubMed PMID: 23878373; PMCID: PMC3800456.

55. Misonou H, Thompson SM, Cai X. Dynamic regulation of the Kv2.1 voltage-gated potassium channel during brain ischemia through neuroglial interaction. J Neurosci. 2008;28(34):8529–38. doi: 10.1523/JNEUROSCI.1417-08.2008. PubMed PMID: 18716211; PMCID: PMC2951025.

56. Leek AN, Quinn JA, Krapf D, Tamkun MM. GLT-1a glutamate transporter nanocluster localization is associated with astrocytic actin and neuronal Kv2 clusters at sites of neuron-astrocyte contact. Front Cell Dev Biol. 2024;12:1334861. Epub 20240201. doi: 10.3389/fcell.2024.1334861. PubMed PMID: 38362041; PMCID: PMC10867268.

57. Hoshi T, Zagotta WN, Aldrich RW. Biophysical and molecular mechanisms of Shaker potassium channel inactivation. Science. 1990;250(4980):533–8. doi: 10.1126/science.2122519. PubMed PMID: 2122519.

58. Zagotta WN, Hoshi T, Aldrich RW. Restoration of inactivation in mutants of Shaker potassium channels by a peptide derived from ShB. Science. 1990;250(4980):568–71. doi: 10.1126/science.2122520. PubMed PMID: 2122520.

59. Selvakumar P, Swartz KJ, Fernandez-Marino AI. Nanobody regulation of C-type inactivation in Kv1.3 channels. Nat Commun. 2026;17(1). Epub 20260804. doi: 10.1038/s41467-026-74630-8. PubMed PMID: 42680746; PMCID: PMC13534573.

60. Liin SI, Yazdi S, Ramentol R, Barro-Soria R, Larsson HP. Mechanisms Underlying the Dual Effect of Polyunsaturated Fatty Acid Analogs on Kv7.1. Cell Rep. 2018;24(11):2908–18. doi: 10.1016/j.celrep.2018.08.031. PubMed PMID: 30208316; PMCID: PMC6190921.

61. Yazdi S, Nikesjo J, Miranda W, Corradi V, Tieleman DP, Noskov SY, Larsson HP, Liin SI. Identification of PUFA interaction sites on the cardiac potassium channel KCNQ1. J Gen Physiol. 2021;153(6). Epub 20210503. doi: 10.1085/jgp.202012850. PubMed PMID: 33939797; PMCID: PMC8097404.

62. Lolicato M, Arrigoni C, Mori T, Sekioka Y, Bryant C, Clark KA, Minor DL, Jr. K(2P)2.1 (TREK-1)-activator complexes reveal a cryptic selectivity filter binding site. Nature. 2017;547(7663):364–8. Epub 20170710. doi: 10.1038/nature22988. PubMed PMID: 28693035; PMCID: PMC5778891.

63. Mondal A, Niranjan S, Minor DL, Jr. Structural evidence that a lipid plug controls K(2P)6.1(TWIK-2) function. Nat Commun. 2026;17(1). Epub 20260616. doi: 10.1038/s41467-026-74535-6. PubMed PMID: 42303995; PMCID: PMC13448071.

64. Schmidpeter PAM, Petroff JT, 2nd, Khajoueinejad L, Wague A, Frankfater C, Cheng WWL, Nimigean CM, Riegelhaupt PM. Membrane phospholipids control gating of the mechanosensitive potassium leak channel TREK1. Nat Commun. 2023;14(1):1077. Epub 20230225. doi: 10.1038/s41467-023-36765-w. PubMed PMID: 36841877; PMCID: PMC9968290.

65. Lopatin AN, Nichols CG. [K+] dependence of polyamine-induced rectification in inward rectifier potassium channels (IRK1, Kir2.1). J Gen Physiol. 1996;108(2):105–13. doi: 10.1085/jgp.108.2.105. PubMed PMID: 8854340; PMCID: PMC2229312.

66. Loussouarn G, Makhina EN, Rose T, Nichols CG. Structure and dynamics of the pore of inwardly rectifying K(ATP) channels. J Biol Chem. 2000;275(2):1137–44. doi: 10.1074/jbc.275.2.1137. PubMed PMID: 10625656.

67. Lolicato M, Natale AM, Abderemane-Ali F, Crottes D, Capponi S, Duman R, Wagner A, Rosenberg JM, Grabe M, Minor DL, Jr. K(2P) channel C-type gating involves asymmetric selectivity filter order-disorder transitions. Sci Adv. 2020;6(44). Epub 20201030. doi: 10.1126/sciadv.abc9174. PubMed PMID: 33127683; PMCID: PMC7608817.

68. Cordero-Morales JF, Cuello LG, Zhao Y, Jogini V, Cortes DM, Roux B, Perozo E. Molecular determinants of gating at the potassium-channel selectivity filter. Nat Struct Mol Biol. 2006;13(4):311–8. Epub 20060312. doi: 10.1038/nsmb1069. PubMed PMID: 16532009.

69. Cuello LG, Cortes DM, Perozo E. The gating cycle of a K(+) channel at atomic resolution. Elife. 2017;6. Epub 20171122. doi: 10.7554/eLife.28032. PubMed PMID: 29165243; PMCID: PMC5711375.

70. Cuello LG, Jogini V, Cortes DM, Pan AC, Gagnon DG, Dalmas O, Cordero-Morales JF, Chakrapani S, Roux B, Perozo E. Structural basis for the coupling between activation and inactivation gates in K(+) channels. Nature. 2010;466(7303):272–5. doi: 10.1038/nature09136. PubMed PMID: 20613845; PMCID: PMC3033755.

71. Cuello LG, Jogini V, Cortes DM, Perozo E. Structural mechanism of C-type inactivation in K(+) channels. Nature. 2010;466(7303):203–8. doi: 10.1038/nature09153. PubMed PMID: 20613835; PMCID: PMC3033749.

72. Gibor G, Yakubovich D, Rosenhouse-Dantsker A, Peretz A, Schottelndreier H, Seebohm G, Dascal N, Logothetis DE, Paas Y, Attali B. An inactivation gate in the selectivity filter of KCNQ1 potassium channels. Biophys J. 2007;93(12):4159–72. Epub 20070817. doi: 10.1529/biophysj.107.107987. PubMed PMID: 17704175; PMCID: PMC2098732.

73. Abrahamyan A, Eldstrom J, Sahakyan H, Karagulyan N, Mkrtchyan L, Karapetyan T, Sargsyan E, Kneussel M, Nazaryan K, Schwarz JR, Fedida D, Vardanyan V. Mechanism of external K+ sensitivity of KCNQ1 channels. J Gen Physiol. 2023;155(5). Epub 20230221. doi: 10.1085/jgp.202213205. PubMed PMID: 36809486; PMCID: PMC9960071.

74. Eichmann C, Frey L, Maslennikov I, Riek R. Probing Ion Binding in the Selectivity Filter of the KcsA Potassium Channel. J Am Chem Soc. 2019;141(18):7391–8. Epub 20190429. doi: 10.1021/jacs.9b01092. PubMed PMID: 30973010.

75. Renart ML, Montoya E, Giudici AM, Poveda JA, Fernandez AM, Morales A, Gonzalez- Ros JM. Selective exclusion and selective binding both contribute to ion selectivity in KcsA, a model potassium channel. J Biol Chem. 2017;292(37):15552–60. Epub 20170804. doi: 10.1074/jbc.M117.795807. PubMed PMID: 28778926; PMCID: PMC5602411.

76. MacKinnon R, Latorre R, Miller C. Role of surface electrostatics in the operation of a high-conductance Ca2+-activated K+ channel. Biochemistry. 1989;28(20):8092–9. doi: 10.1021/bi00446a020. PubMed PMID: 2605175.

77. Bezanilla F, Armstrong CM. Gating currents of the sodium channels: three ways to block them. Science. 1974;183(4126):753–4. doi: 10.1126/science.183.4126.753. PubMed PMID: 4821243.

78. Meng EC, Goddard TD, Pettersen EF, Couch GS, Pearson ZJ, Morris JH, Ferrin TE. UCSF ChimeraX: Tools for structure building and analysis. Protein Sci. 2023;32(11):e4792. doi: 10.1002/pro.4792. PubMed PMID: 37774136; PMCID: PMC10588335.

