## Supplementary Material for "An allosteric network of residues controls Kv2.1 conductance in response to extracellular K^+^"

### Supplementary Figures

**a**

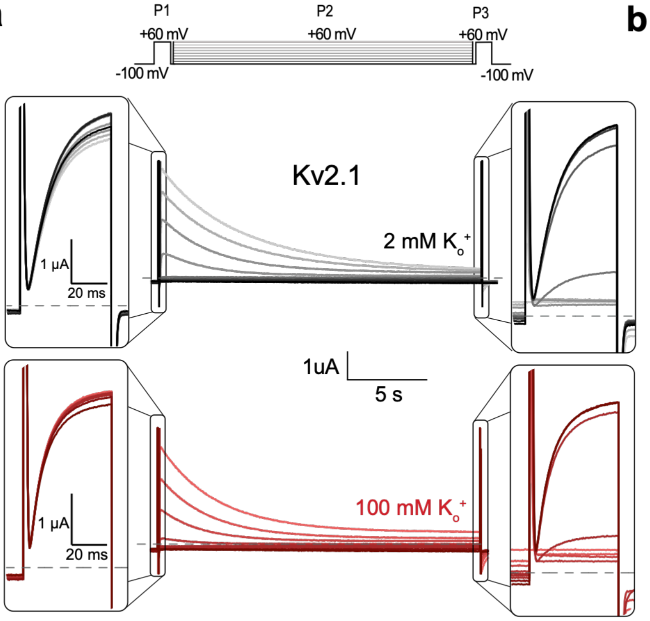


**b**

| | V1/2 (mV) | SEM | *z* | SEM | n | y | External [$K^+$] |
|---|---|---|---|---|---|---|---|
| Kv2.1 | -28.9 | 1.1 | -4.5 | 0.1 | 9 | 4 | 2K |
| Kv2.1 | -28.8 | 1.5 | -5.3 | 0.2 | 6 | 3 | 100K |

**c**

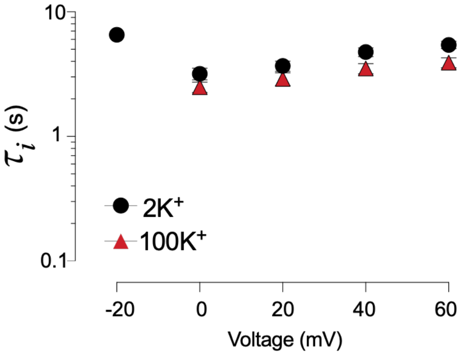


**Supplementary Figure 1. Kv2.1 inactivation properties in 2mM and 100mM extracellular $K^+$.** **a**. Current families of Kv2.1 wildtype recorded in 2mM (*top, black*) and 100mM (*bottom, red*) extracellular $K^+$ using TEVC with a three pulse protocol depicted above. Darker lines correspond to more negative voltages as reflected in the pulse protocol. **b**. Half-inactivation voltages (V1/2) of each external $K^+$ condition were obtained by fitting the Boltzmann equation to inactivation-voltage curves of individual oocytes, to obtain V1/2 (midpoint) and z (steepness) (Figure 1). Values of n indicate the number of cells studied and values of y indicate the number of independent experiments. **c.** Time constants of Kv2.1 inactivation from oocytes in 2mM (*black circles*) and 100mM (*red triangles*) extracellular $K^+$ plotted as a function of P2 test voltage. Each oocyte was recorded in both 2 and 100mM $K^+$. Tau of inactivation was obtained by fitting a single exponential function to the test currents in pulse 2. Replicates of n=cells, N= biological replicates; n= 5, N=2. Data are represented as mean ± SEM.

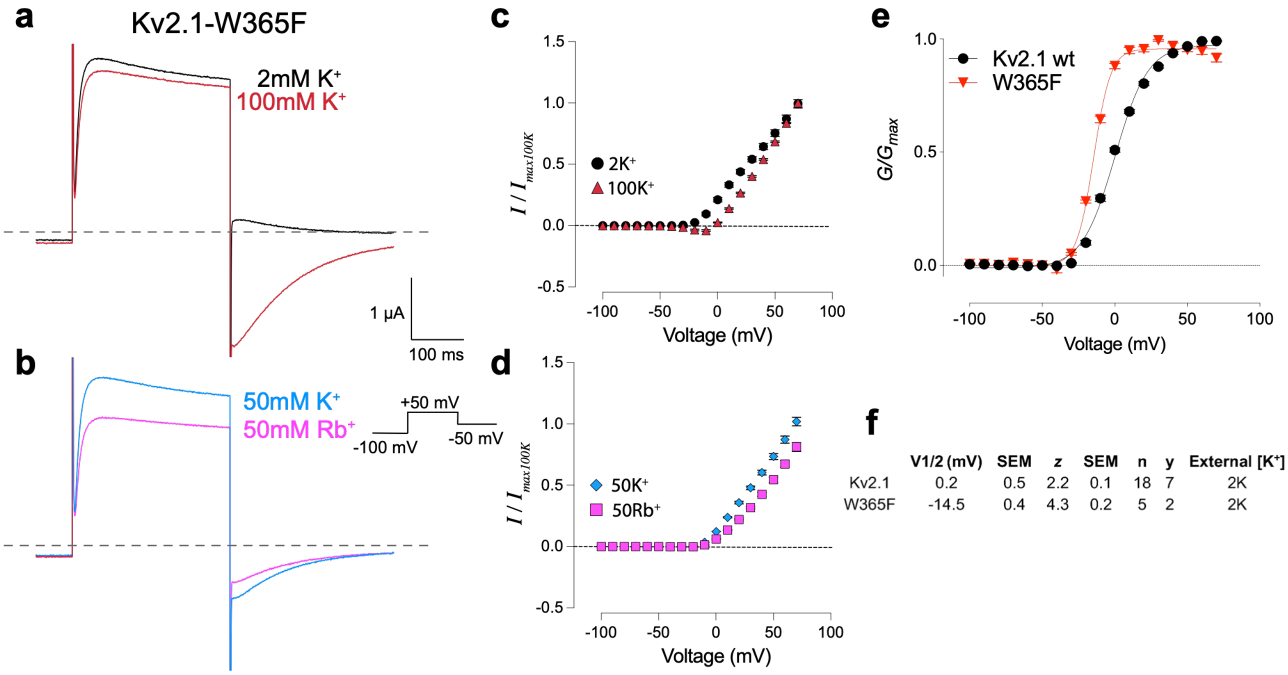


**f**

| | V1/2 (mV) | SEM | *z* | SEM | n | y | External [$K^+$] |
|---|---|---|---|---|---|---|---|
| Kv2.1 | 0.2 | 0.5 | 2.2 | 0.1 | 18 | 7 | 2K |
| W365F | -14.5 | 0.4 | 4.3 | 0.2 | 5 | 2 | 2K |

**Supplementary Figure 2. Kv2.1-W365F produces current phenotypes distinct from the analogous, C-type inactivating Shaker W434F**. **a.** Superimposed representative traces of Kv2.1W365F recorded in extracellular solution containing 2mM (*black*) and 100mM $K^+$ (*red*) or (**b**) equimolar 50mM $K^+$ (*blue*) or 50mM $Rb^+$ (*pink*). Recordings obtained in TEVC using the pulse protocol depicted. Dashed grey line indicates zero current. **c.** Current-Voltage (*I-V*) relations for Kv2.1-W365F were obtained using steady state values of currents recorded in extracellular solution containing 2mM $K^+$ (*black circles*), 100mM $K^+$ (*red triangles*), or (d) 50mM $K^+$ (*blue diamonds*), 50mM $Rb^+$ (*pink squares*), (*n*=3 cells in one independent experiment) recorded in TEVC using the protocol depicted in panel b. **c.** Currents were normalized to the maximum value recorded in the corresponding paired 100mM $K^+$ condition or (**d**) 50mM $K^+$ in the same oocyte, then averaged and presented here as mean ± SEM. Replicates of n=cells, N=biological replicates; $2K^+$: n= 5, N=2, $50K^+$: n= 3, N=1. **e.** Conductance-Voltage (*G-V*) relations were obtained using tail currents normalized for driving force for Kv2.1-W365F (*red inverted triangles*) versus Kv2.1 wildtype (*black circles*) in 2mM extracellular $K^+$ recorded in TEVC using protocols depicted in panel b. Replicates of n= cells, N= biological replicates; Kv2.1: n=18, N=7, W365F: n= 5, N=2. Data represented as mean ± SEM. **f.** The Boltzmann equation was fit to the G-V curves of individual oocytes to obtain values of V1/2 (midpoint) and steepness (z), then averaged and presented here. Values of n indicate the number of oocytes studied, and values of y indicate the number of independent biological replicates studied.

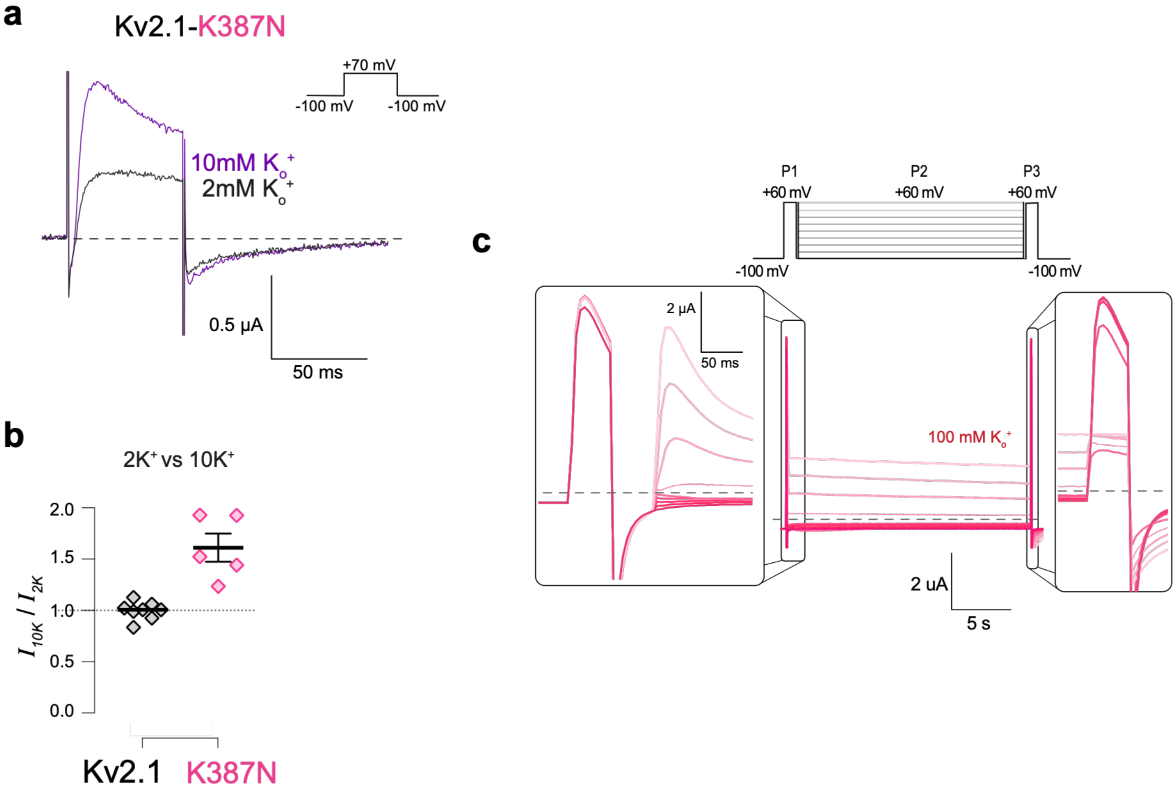


**Supplementary Figure 3. Kv2.1-K387N fast inactivation and exaggerated current size appears at 10mM extracellular $K^+$. a**. Macroscopic current traces elicited at +70mV for Kv2.1-K387N mutation in 2mM and 10 mM $K^+$ extracellular concentration recorded in TEVC using a pulse protocol depicted with P/-4 leak subtraction. Grey dashed line denotes zero current. **b**. Quantification of Kv2.1 (*black*) and Kv2.1-K387N (*pink*) peak current magnitude at +70mV in 2mM and 10mM external $K^+$ normalized to the 10mM $K^+$ condition recorded from the same oocyte. Each point represents a single oocyte. Replicates of n= cells, N= biological replicates; Kv2.1: n=8, N=3, K387N: n= 5, N=1. Line represents mean ± SEM. **c.** Current families of Kv2.1-K387N wildtype recorded in 100mM extracellular $K^+$ in TEVC using the three pulse protocol shown. Darker lines correspond to more negative voltages as reflected in the pulse protocol.

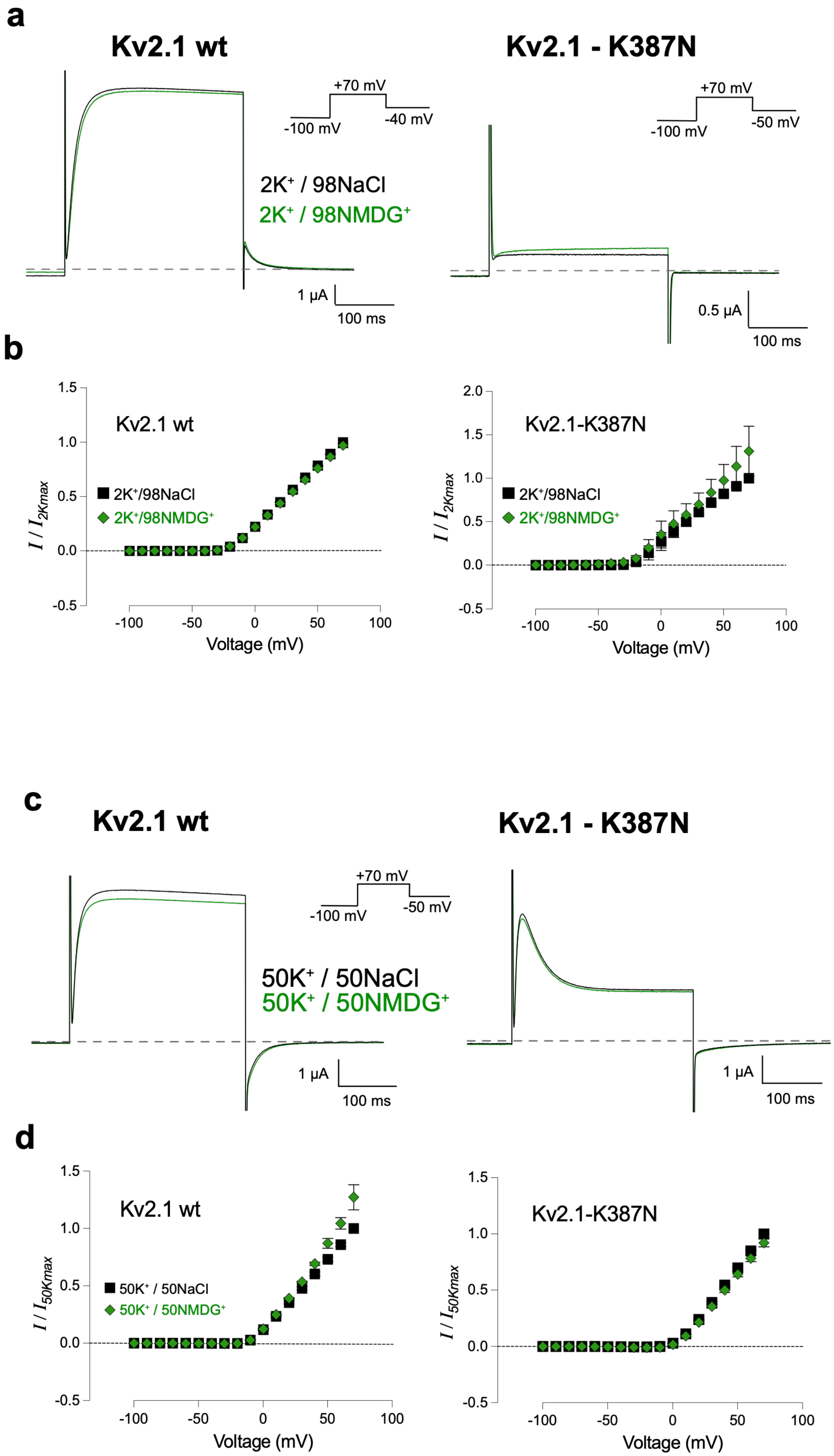

a
Kv2.1 wt
+70 mV
-100 mV
-40 mV
$2K^+$ / 98NaCl
$2K^+$ / $98NMDG^+$
1 µA
100 ms
Kv2.1 - K387N
+70 mV
-100 mV
-50 mV
0.5 µA
100 ms
b
Kv2.1 wt
$2K^+$/98NaCl
$2K^+$/$98NMDG^+$
$I / I_{2Kmax}$
1.5
1.0
0.5
0.0
-0.5
-100 -50 0 50 100
Voltage (mV)
Kv2.1-K387N
$2K^+$/98NaCl
$2K^+$/$98NMDG^+$
$I / I_{2Kmax}$
2.0
1.5
1.0
0.5
0.0
-0.5
-100 -50 0 50 100
Voltage (mV)
c
Kv2.1 wt
+70 mV
-100 mV
-50 mV
$50K^+$ / 50NaCl
$50K^+$ / $50NMDG^+$
1 µA
100 ms
Kv2.1 - K387N
1 µA
100 ms
d
Kv2.1 wt
$50K^+$ / 50NaCl
$50K^+$ / $50NMDG^+$
$I / I_{50Kmax}$
1.5
1.0
0.5
0.0
-0.5
-100 -50 0 50 100
Voltage (mV)
Kv2.1-K387N
$I / I_{50Kmax}$
1.5
1.0
0.5
0.0
-0.5
-100 -50 0 50 100
Voltage (mV)

**Supplementary Figure 4. Currents recorded with substitution of extracellular sodium for impermeant NMDG for Kv2.1 and Kv2.1-K387N. a.** Representative traces and (**b**) Current-Voltage IV relations comparing outward step current magnitude in 2mM extracellular $K^+$ when sodium was replaced with NMDG (*green*) for Kv2.1 wildtype and Kv2.1-K387N. Currents were recorded in TEVC using the protocol depicted for each, then normalized to the maximum value recorded in the corresponding standard, paired $2K^+$ $98Na^+$ (*black*) condition in the same oocyte, then averaged and presented here as mean ± SEM. Replicates of n= cells, N= biological replicates; Kv2.1: n=9, N=2, K387N: n= 3, N=1. Dashed grey lines represent zero current. **c,d**. Same experimental design and analysis as panels (**a,b**), but using higher, 50mM extracellular $K^+$ with sodium replaced by NMDG (*green*) for Kv2.1 wildtype and Kv2.1-K387N. Currents were recorded in TEVC using the protocol depicted for each, then normalized to the maximum value recorded in the corresponding paired $50K^+$-50NaCl condition (*black*) in the same oocyte, then averaged and presented here as mean ± SEM. Replicates of n= cells, N= biological replicates; Kv2.1: n=6, N=1, K387N: n= 4, N=1. Dashed grey lines represent zero current.

**a**

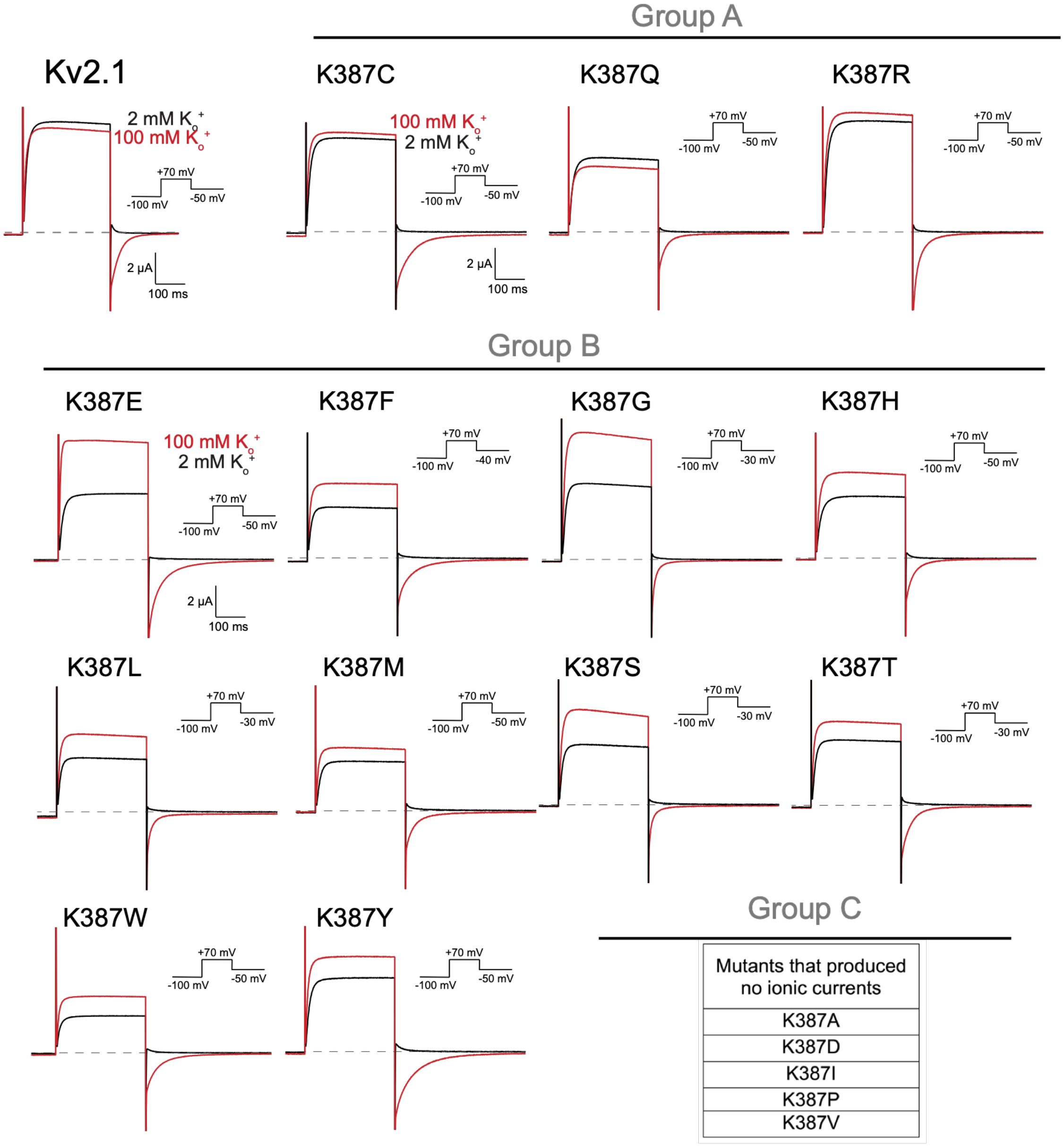


Group C

| Mutants that produced no ionic currents |
| --- |
| K387A |
| K387D |
| K387I |
| K387P |
| K387V |

**b**

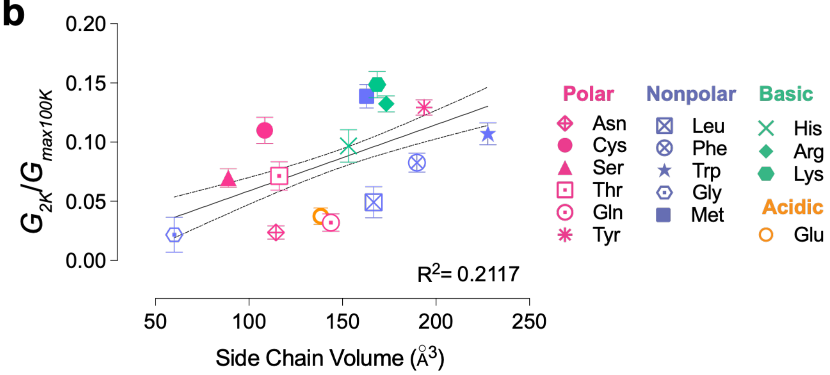


*Replicates*

| | K (wt) | C | E | F | G | H | L | M | N | Q | R | S | T | W | Y |
| --- | --- | --- | --- | --- | --- | --- | --- | --- | --- | --- | --- | --- | --- | --- | --- |
| n | 16 | 8 | 10 | 8 | 9 | 6 | 9 | 9 | 10 | 6 | 9 | 12 | 13 | 13 | 8 |
| N | 7 | 1 | 4 | 2 | 2 | 3 | 2 | 2 | 3 | 2 | 2 | 2 | 2 | 3 | 2 |

**Supplementary Figure 5. Currents produced by side chain substitutions at position K387 in Kv2.1. a.** Representative traces of sidechain substitutions in Kv2.1 at position 387 categorized into three groups based on external $K^+$ dependency of current size, where Group A= Kv2.1 WT like, Group B= Larger amplitude in external $100K^+$ versus $2K^+$, and Group C= no ionic currents observed in 2mM or 100mM external $K^+$. Traces shown were recorded in the same oocyte at +70mV in extracellular 2mM (*black*) and 100 mM $K^+$ (*red*) in TEVC according to the protocol depicted for each. Grey dashed line denotes zero current. **b.** Assessment of correlation between sidechain volume and relative macroscopic conductance at +70mV in 2mM $K^+$ when normalized to paired 100mM $K^+$ recording at the same voltage. Amino acid names are shorted to three letter abbreviations in the legend. Individual points represent mean ± SEM for a given mutation. Replicates summarized in panel d, where n= cells, N= biological replicates. Simple linear regression of all individual points, $r^2$= 0.2117, slope= 0.0005, CI=0.0003 to 0.0007, F value = 43.72, n=148, p value $< 0.0001$. (*lower)* Replicates used to obtain values presented in panel b, where n=individual cells and N= biological replicates for each amino acid presented here with the one letter abbreviation. Kv2.1 wildtype contains a lysine (K, wt).

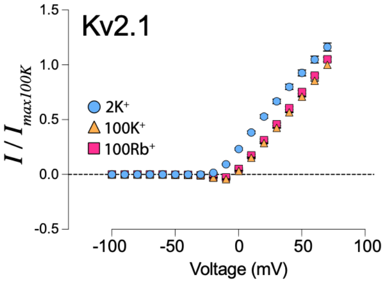


*Replicates*

| | K (wt) | C | E | F | G | H | L | M | N | Q | R | S | T | W | Y |
|---|---|---|---|---|---|---|---|---|---|---|---|---|---|---|---|
| **n** | 25 | 7 | 10 | 8 | 9 | 6 | 9 | 9 | 10 | 7 | 9 | 12 | 13 | 13 | 8 |
| **N** | 8 | 1 | 4 | 2 | 2 | 3 | 2 | 2 | 6 | 3 | 3 | 2 | 2 | 3 | 2 |

#### Group A

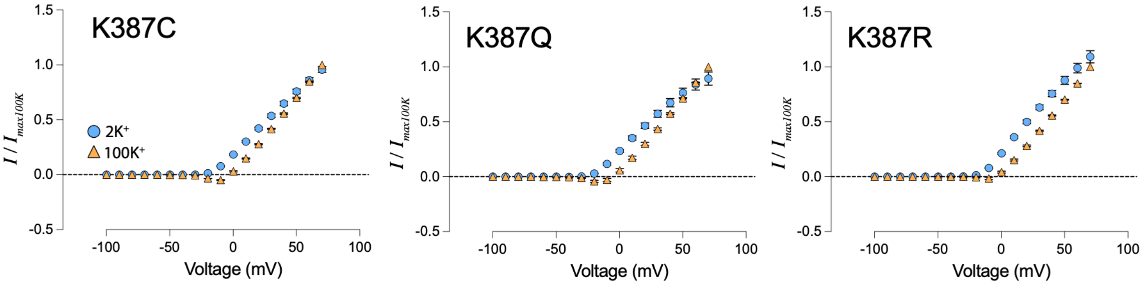


#### Group B

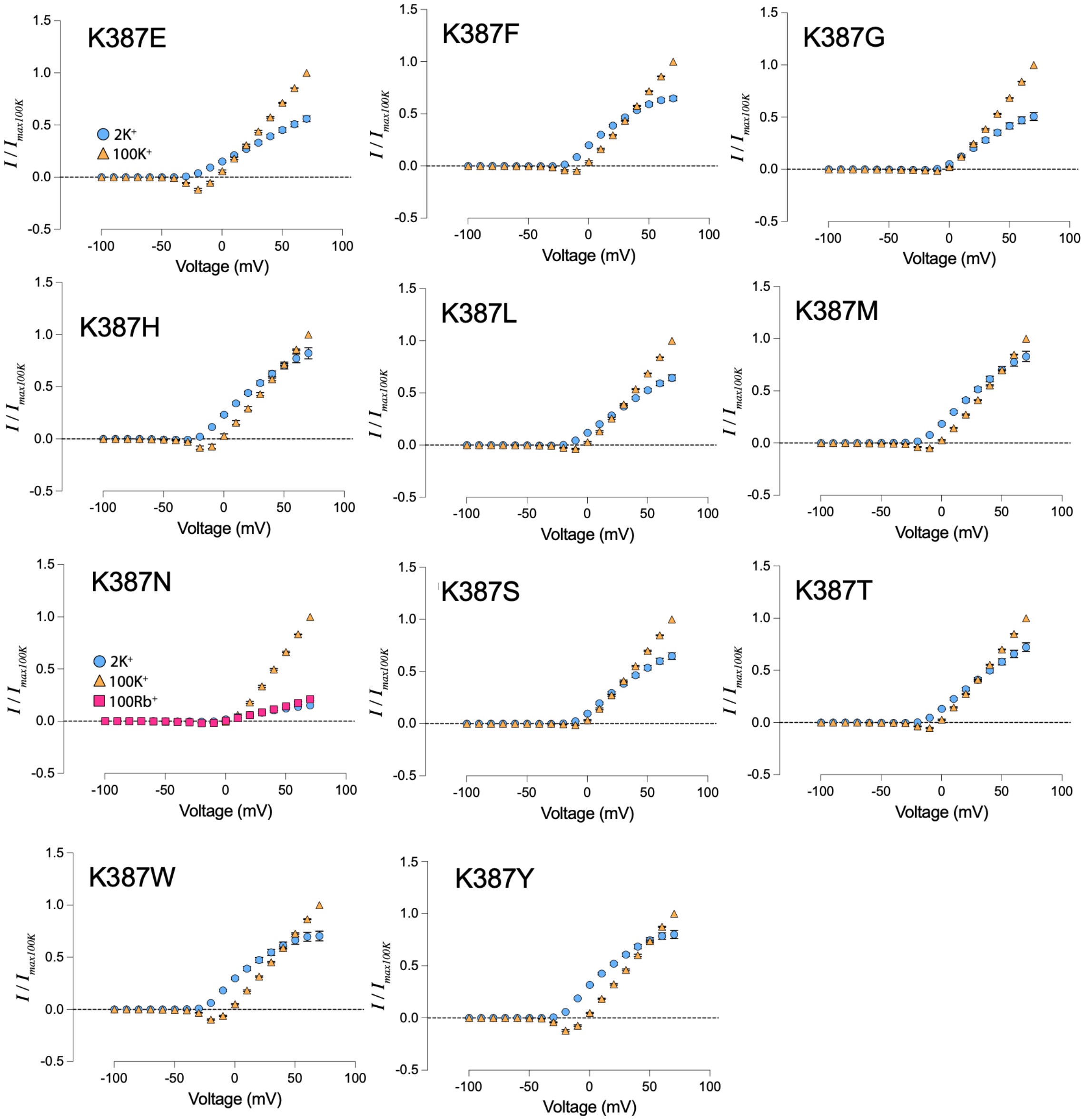

**Supplementary Figure 6. Current-Voltage relations in extracellular 2mM $K^+$, 100mM $K^+$ and if applicable 100mM $Rb^+$, for Kv2.1-K387x mutants. a.** Current-Voltage (*I-V*) relations for all sidechains tested at position 387 categorized into groups based on external $K^+$ dependency of current size, where Group A= Kv2.1 WT like and Group B= Exaggerated amplitude in external 100 $K^+$ versus 2$K^+$. Measurements were obtained using current amplitude at steady state, or peak for faster inactivating currents like K387N, in extracellular solution containing 2mM $K^+$ (*blue circles*), 100mM $K^+$ (*orange triangles*), and if tested, 100mM $Rb^+$ (*pink squares*) using protocols depicted in Figure S5. Currents were normalized to the maximum value recorded in the corresponding paired 100mM $K^+$ condition in the same oocyte, then averaged and presented here as mean ± SEM. For 2mM vs 100mM $K^+$ paired experiments, replicates are shown in the upper right box where n= cells, N= biological replicates. For 100mM $Rb^+$ vs 100mM $K^+$, Kv2.1 and K387N n=7, N=3.

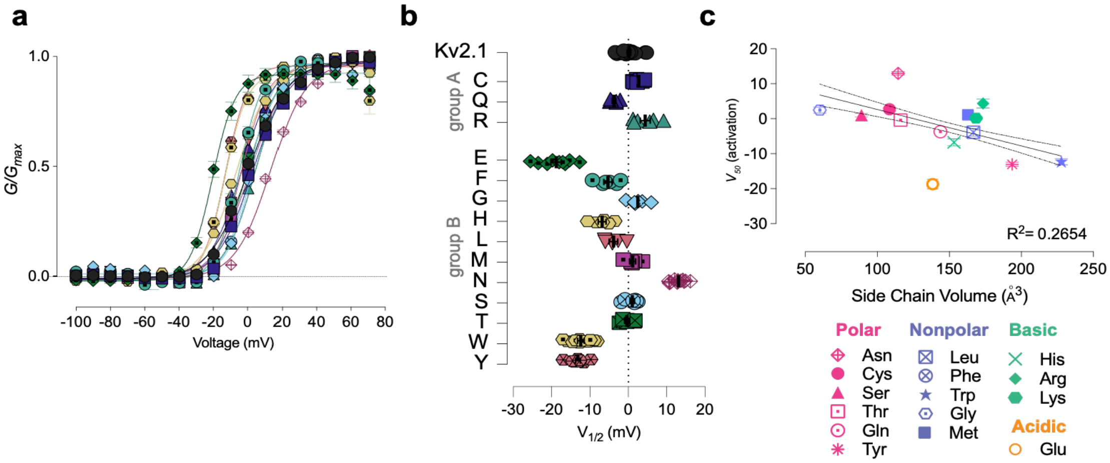


**d**

| | V1/2 (mV) | SEM | *z* | SEM | n | y | External [$K^+$] |
|---|---|---|---|---|---|---|---|
| Kv2.1 | 0.2 | 0.5 | 2.2 | 0.1 | 18 | 7 | 2K |
| K387C | 2.7 | 0.4 | 2.4 | 0.1 | 8 | 2 | 2K |
| K387E | -18.7 | 1.3 | 3.4 | 0.3 | 9 | 4 | 2K |
| K387F | -5.3 | 1.1 | 3.7 | 0.2 | 6 | 2 | 2K |
| K387G | 2.5 | 0.9 | 3.5 | 0.1 | 6 | 2 | 2K |
| K387H | -6.8 | 1.0 | 2.7 | 0.3 | 6 | 2 | 2K |
| K387L | -3.9 | 1.1 | 3.3 | 0.3 | 5 | 2 | 2K |
| K387M | 1.1 | 0.8 | 2.4 | 0.1 | 5 | 2 | 2K |
| K387N | 13.0 | 0.5 | 2.5 | 0.1 | 12 | 4 | 100K |
| K387Q | -3.7 | 0.4 | 2.7 | 0.1 | 6 | 2 | 2K |
| K387R | 4.4 | 1.3 | 2.9 | 0.2 | 6 | 2 | 2K |
| K387S | 1.0 | 0.5 | 3.6 | 0.2 | 8 | 2 | 2K |
| K387T | -0.4 | 0.6 | 2.7 | 0.1 | 7 | 2 | 2K |
| K387W | -12.3 | 0.8 | 3.6 | 0.2 | 11 | 2 | 2K |
| K387Y | -13.1 | 0.6 | 3.9 | 0.1 | 10 | 2 | 2K |

**Supplementary Figure 7. Conductance-Voltage relations for Kv2.1-K387x mutants.**
**a.** Conductance-Voltage (*G-V*) relations of Kv2.1-K387 mutant channels were obtained using tail currents normalized for driving force for all sidechains tested at pos. 387 versus wildtype (*black circles*) in external 2mM $K^+$ recorded in TEVC, except for K387N which only produced tail currents large enough to resolve and fit a Boltzmann in 100mM $K^+$, using protocols depicted in Figure S5. Symbols correspond to sidechains substituted as shown in panel b. Data represented as mean ± SEM. **b.** Half-activating voltages (V1/2) were calculated from G-V curves of individual oocytes by fitting the Boltzmann equation to obtain values of V1/2 (midpoint). Group A= Kv2.1 WT like, Group B= Exaggerated amplitude in external $100K^+$ versus 2 $K^+$. Replicates are shown in panel d. Data represented as mean ± SEM. Each data point represents an individual oocyte. **c.** Correlation between side chain volume and V1/2 activation for each sidechain tested. Simple linear regression of all individual points, $r^2$= 0.2654, slope=-0.1041, CI=0-0.1353 to -0.0729, F value = 43.72,

$n=123$, p value $< 0.0001$. **d.** The Boltzmann equation was fit to the G-V curves of each oocyte, then averaged to obtain values of V1/2 (midpoint of activation) and steepness (z). Values of n indicate the number of oocytes studied, and values of y indicate the number of independent biological replicates studied.

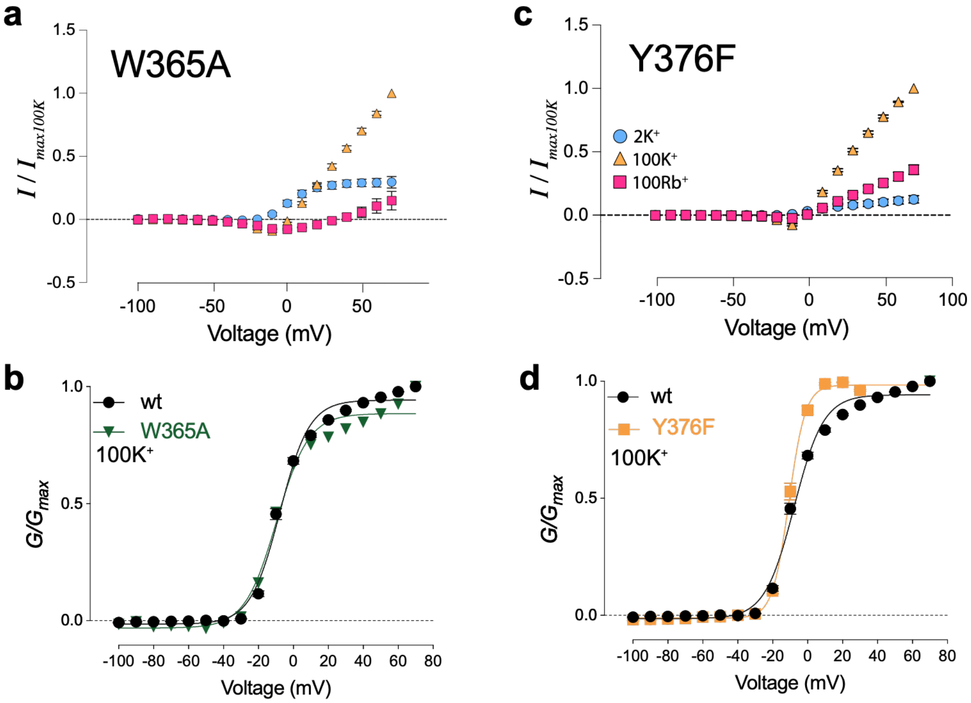


**e**

| | V1/2 (mV) | SEM | *z* | SEM | n | y | External [$K^+$] |
|---|---|---|---|---|---|---|---|
| Kv2.1 | -7.7 | 0.8 | 3.1 | 0.1 | 19 | 10 | 100K |
| Y376F | -10.6 | 0.7 | 5.5 | 0.2 | 9 | 2 | 100K |
| W365A | -10.3 | 1.3 | 3.1 | 0.2 | 5 | 2 | 100K |

**Supplemental Figure 8. Current-Voltage and Conductance-Voltage relations for Kv2.1-W365A and Kv2.1-Y376F. a, c** Current-Voltage (*I-V*) relations for Kv2.1-Y376F and Kv2.1-W365A obtained using steady state values in extracellular solution containing 2mM $K^+$ (*blue circles*), 100mM $K^+$ (*orange triangles*), and 100mM $Rb^+$ (*pink squares*) using protocols depicted in Figure 3. Currents were normalized to the maximum value recorded in the corresponding paired 100mM $K^+$ condition in the same oocyte, then averaged and presented here as mean ± SEM. Replicates of n= cells, N= biological replicates; W365A: n=7, N=2, Y376F: n= 9, N=2. **b,d.** Conductance-Voltage (*G-V*) relations were obtained using tail currents normalized for driving force for Kv2.1-Y376F *(orange circles*) and Kv2.1-W365A *(green inverted triangles*) versus Kv2.1 wildtype (*black circles*) in the extracellular $K^+$ condition denoted on the graph recorded in TEVC using protocols depicted in Figures 1, 3. Replicates of n= cells, N= biological replicates; Kv2.1: n=18, N=7, W365A: n=5, N=2, Y376F: n= 9, N=2. Data represented as mean ± SEM. **e.** The Boltzmann equation was fit to the G-V curves of individual oocytes to obtain values of V1/2 (midpoint) and steepness (z), then averaged and presented here. Values of n indicate the number of oocytes studied, and values of y indicate the number of independent biological replicates studied.

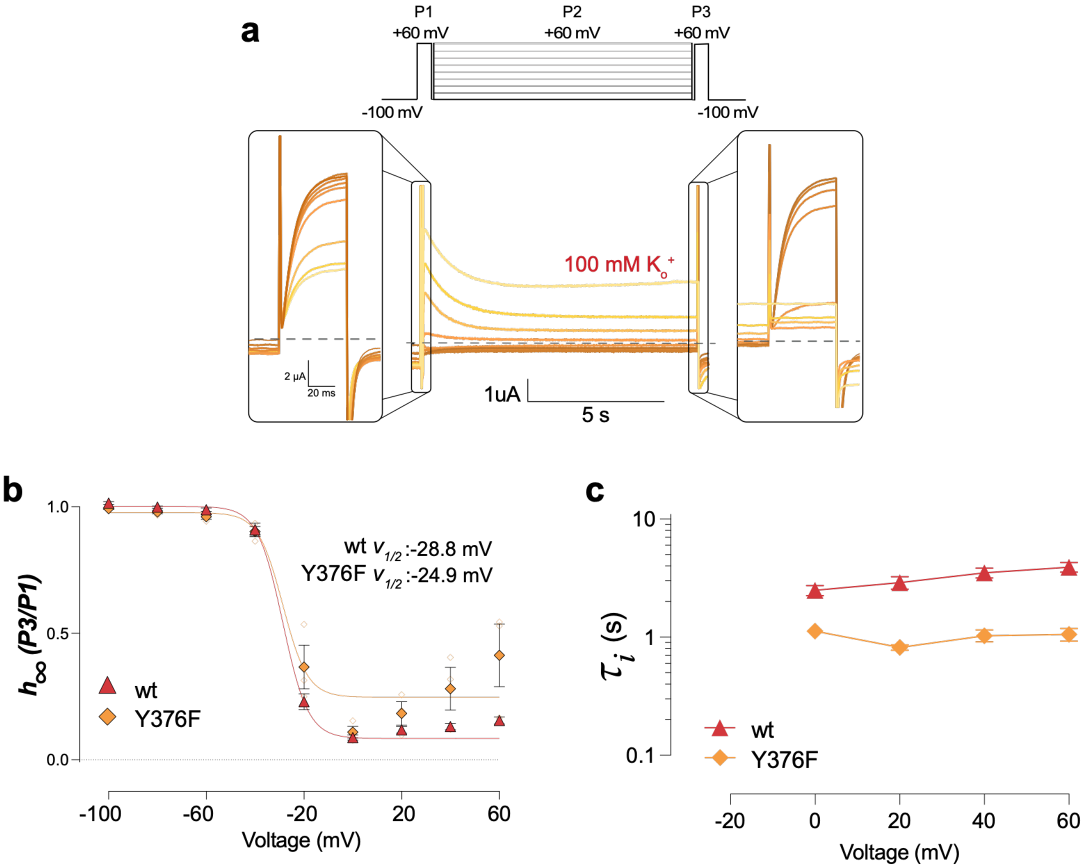


**d**

| | V1/2 (mV) | SEM | *z* | SEM | n | y | External [$K^+$] |
| --- | --- | --- | --- | --- | --- | --- | --- |
| Kv2.1 | -28.8 | 1.5 | -5.3 | 0.2 | 6 | 3 | 100K |
| Y376F | -24.9 | 2.4 | -4.0 | 0.3 | 3 | 3 | 100K |

**Supplementary Figure 9. Inactivation properties of Kv2.1-Y376F measured in 100mM extracellular $K^+$. a.** Current families of Kv2.1-Y376F recorded in in 100mM extracellular $K^+$ in TEVC were obtained using the three pulse protocol depicted. Darker lines correspond to more negative voltages as reflected in the pulse protocol. **b.** Plot of the fraction of inactivated channels as a function of P2 voltage, calculated as current amplitude at P3/P1. Half-inactivation voltages (V1/2) were obtained by fitting the Boltzmann equation to inactivation-voltage curves of individual oocytes, then the V1/2 values were averaged. Replicates of n= cells, N= biological replicates; Kv2.1: n=6, N=3, Y376F: n= 3, N=3. Data are represented as mean ± SEM. **c.** Time constants of inactivation plotted as a function of P2 test voltage. Tau of inactivation was obtained by fitting a single exponential function to the test currents in pulse 2. Replicates of n= cells, N= biological replicates; Kv2.1: n=6, N=3, Y376F: n= 3, N=3. Data are represented as mean ± SEM. **c.** Half-inactivation voltages (V1/2) of each external $K^+$ condition were obtained by fitting the Boltzmann equation to inactivation-voltage curves of individual oocytes, to obtain $V1/2$ (midpoint) and $z$ (steepness). Values of $n$ indicate the number of cells studied and values of $y$ indicate the number of independent experiments.

**a**

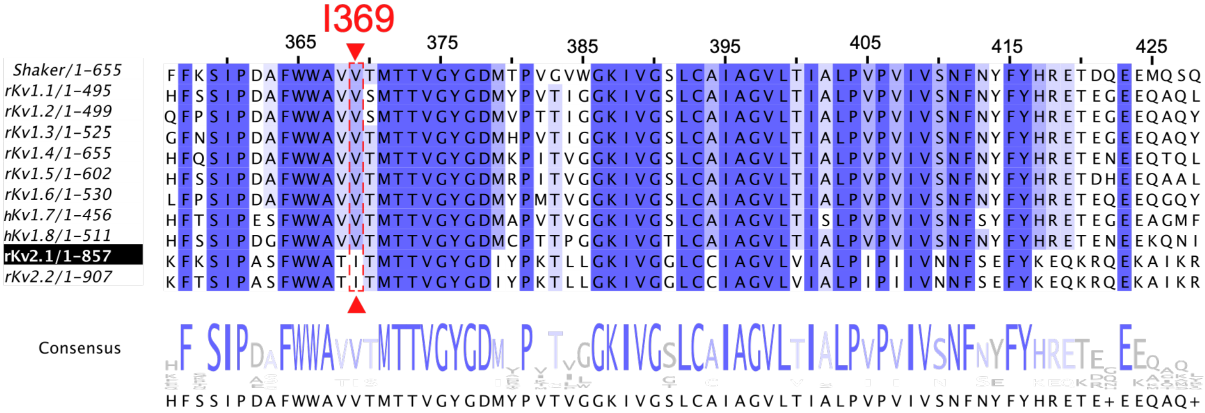


**Supplementary Figure 10. Sequence alignment of Shaker, Kv1 and Kv2 families. a.** Sequence alignment of Shaker (*Drosphophila melanogaster*), Kv1 family (*Rattus norvegicus or Homo sapiens* as indicated with “r” or “h”), and Kv2s (*Rattus norvegicus*). Percent identity is represented with blue coloring and the consensus logo plot in the lower panel. The largest letters and darkest blue regions represent 100% percent identity, with color and letter size both lightening and shrinking with decreasing identity. Red arrow highlights the divergent rKv2.1-I369, which is a valine in all other Kv1s. MAFFT alignment was done in Jalview using a 50% conservation threshold.

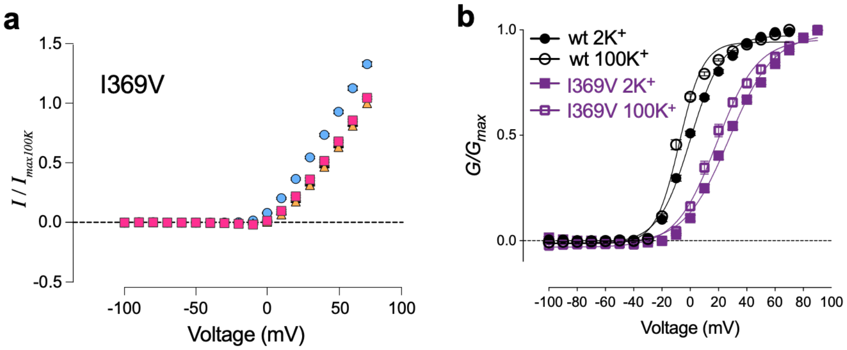


**c**

| | V1/2 (mV) | SEM | *z* | SEM | n | y | External [$K^+$] |
|---|---|---|---|---|---|---|---|
| Kv2.1 | 0.2 | 0.5 | 2.2 | 0.1 | 18 | 7 | 2K |
| I369V | 27.5 | 1.2 | 1.6 | 0.0 | 9 | 3 | 2K |
| Kv2.1 | -7.7 | 0.8 | 3.1 | 0.1 | 19 | 10 | 100K |
| I369V | 18.8 | 1.7 | 1.8 | 0.1 | 8 | 2 | 100K |

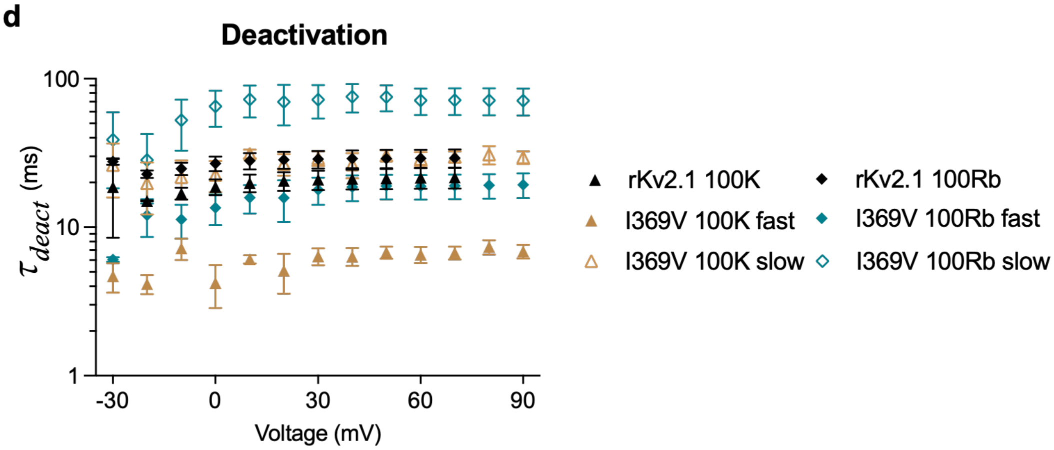


**Supplementary Figure 11. Biophysical characterization of Kv2.1-I369V in 2mM and 100mM extracellular $K^+$. a.** Current-Voltage (*I-V*) relations for Kv2.1-369V obtained using steady state values in extracellular solution containing 2mM $K^+$ (*blue circles*), 100mM $K^+$ (*orange triangles*), and 100mM $Rb^+$ (*pink squares*) using protocols depicted in Figure 4. Currents were normalized to the maximum value recorded in the corresponding paired 100mM $K^+$ condition in the same oocyte, then averaged and presented here as mean ± SEM. Replicates of n= cells, N= biological replicates; $2K^+$: n=14, N=3, $100Rb^+$: n= 9, N=3. **b.** Conductance-Voltage (*G-V*) relations were obtained using tail currents normalized for driving force Kv2.1-I369V (*purple squares*) versus Kv2.1 wildtype (*black circles*) in extracellular 2mM (*filled symbols)* or 100mM (*empty symbols)* $K^+$ condition denoted on the graph recorded in TEVC using protocols depicted in Figures 1,4. Replicates are shown in panel c. Data represented as mean ± SEM. **c.** The Boltzmann equation was fit to the G-V curves of individual oocytes to obtain values of V1/2 (midpoint) and steepness (z), then averaged and presented here. Values of n indicate the number of oocytes studied, and values of y indicate the number of independent biological replicates studied. **d.** Time constants of Kv2.1 and I369V deactivation in either external 100mM $K^+$ (*triangles*)

or 100mM $Rb^+$ (*diamonds*) plotted as a function of the test voltage preceding tail currents. Inward tail currents were elicited by repolarizing from voltage stimulus to either -50mV (Kv2.1) or -30mV (I369V). Each oocyte was recorded in both solutions. Tau(s) of deactivation were obtained by fitting a single or double exponential function to the tail currents. Replicates of n= cells, N= biological replicates; Kv2.1: n=3, N=1, I369V: n= 4, N=1. Data are represented as mean ± SEM.

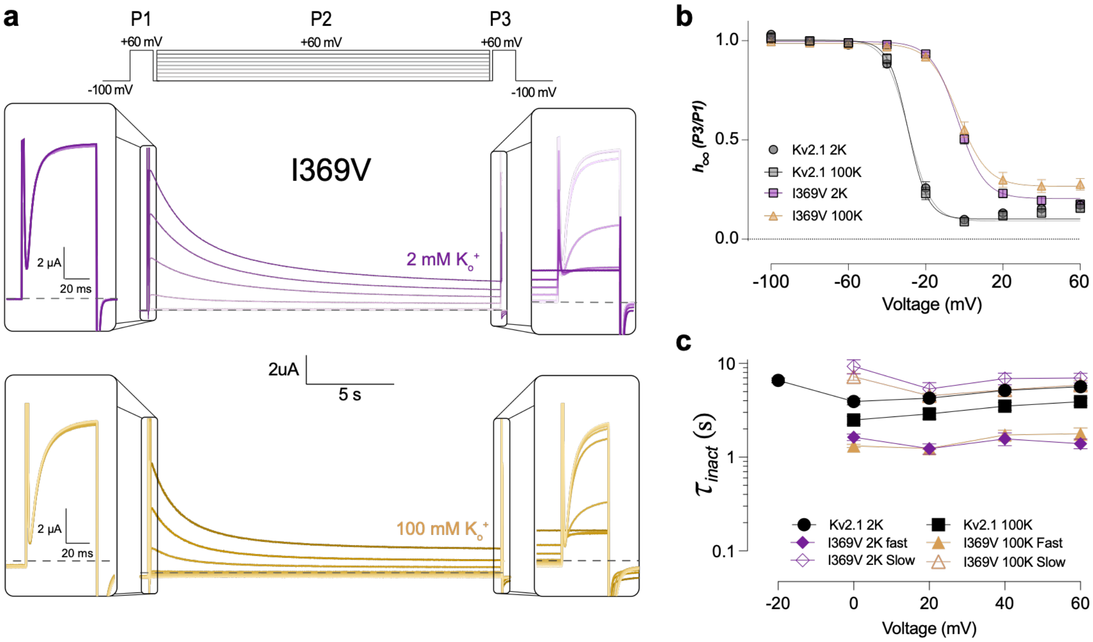


**d**

| | V1/2 (mV) | SEM | *z* | SEM | n | y | External [$K^+$] |
|---|---|---|---|---|---|---|---|
| Kv2.1 | -28.9 | 1.1 | -4.5 | 0.1 | 9 | 4 | 2K |
| I369V | -3.0 | 0.9 | -3.5 | 0.2 | 4 | 3 | 2K |
| Kv2.1 | -28.8 | 1.5 | -5.3 | 0.2 | 6 | 3 | 100K |
| I369V | -3.0 | 0.8 | -3.4 | 0.1 | 5 | 1 | 100K |

**Supplemental Figure 12. Inactivation properties of Kv2.1-I369V in 2mM and 100mM extracellular $K^+$. a.** Current families of Kv2.1-I369V (*bottom*) recorded in in 2mM or 100mM extracellular $K^+$ in TEVC obtained using the three pulse protocol depicted. Lighter colored lines correspond to more negative voltages as reflected in the pulse protocol. **b.** Plot of the fraction of inactivated channels as a function of P2 voltage, calculated as current amplitude at P3/P1. Half-inactivation voltages (V1/2) were obtained by fitting the Boltzmann equation to inactivation voltage curves of individual oocytes, then the V1/2 values were averaged. Replicates of n= cells, N= biological replicates; Kv2.1 2$K^+$: n=9, N=4, Kv2.1 100$K^+$: n=6, N=3, I369V 2$K^+$: n=4, N=3, I369V 100$K^+$: n=5, N=1. Data are represented as mean ± SEM. **c**. Time constants of inactivation plotted as a function of P2 test voltage. Tau of inactivation was obtained by fitting a single exponential function to the test currents in pulse 2. Replicates of n= cells, N= biological replicates; Kv2.1 2$K^+$: n=6, N=2, Kv2.1 100$K^+$: n=5, N=2, I369V 2$K^+$: n=5, N=3, I369V 100$K^+$: n=5, N=1. Data are represented as mean ± SEM. **d.** Half-inactivation voltages (V1/2) of each external $K^+$ condition were obtained by fitting the Boltzmann equation to inactivation-voltage curves of individual oocytes, to obtain V1/2 (midpoint) and z (steepness). Values of n indicate the number of cells studied and values of y indicate the number of independent experiments.

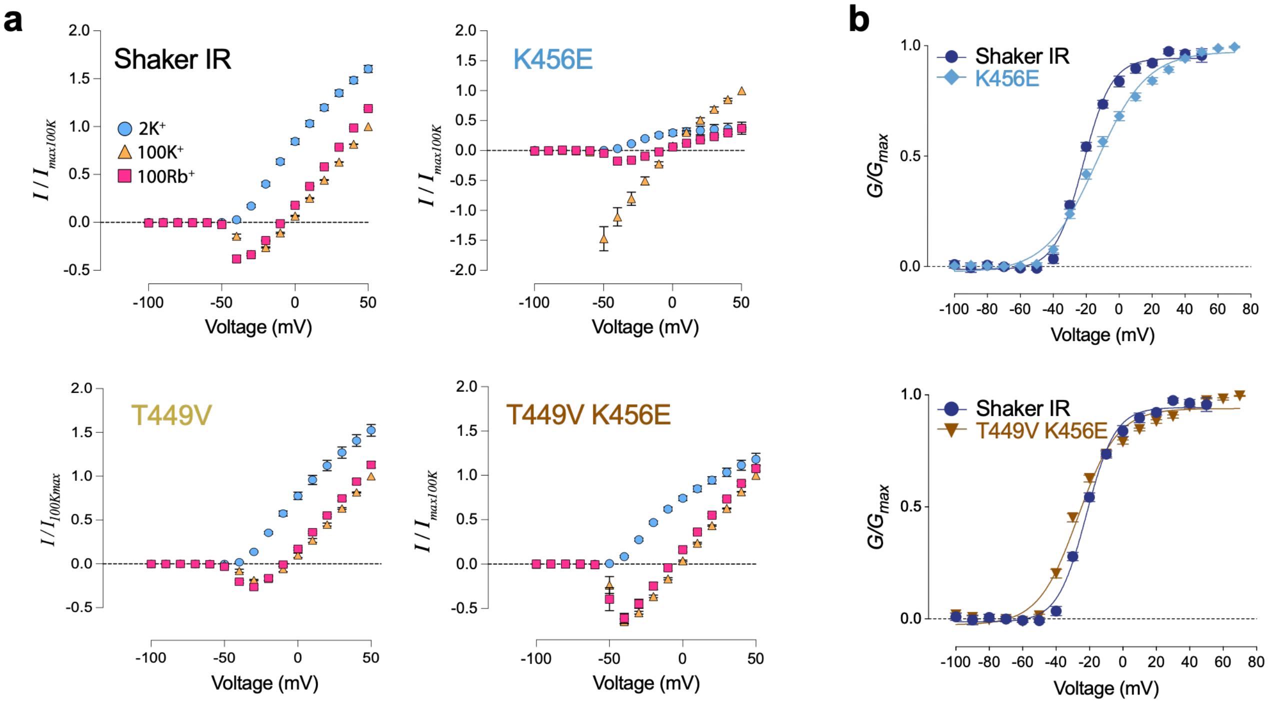


**c**

| | V1/2 (mV) | SEM | *z* | SEM | n | y | External [$K^+$] |
|---|---|---|---|---|---|---|---|
| Shaker IR | -21.8 | 0.9 | 3.0 | 0.3 | 7 | 4 | 2K |
| Shaker IR K456E | -13.8 | 1.4 | 1.7 | 0.1 | 13 | 5 | 2K |
| Shaker IR T449V K456I | -26.9 | 0.7 | 2.2 | 0.1 | 11 | 3 | 2K |

**Supplementary Figure 13. Current-Voltage and Conductance-Voltage relations of Shaker IR and Shaker IR mutants. a.** Current-Voltage (*I-V*) relations for Shaker IR, Shaker IR-K456E, Shaker IRT449V K456E, and Shaker IR-T449V were obtained using steady state or peak macroscopic current values in extracellular solution containing 2mM $K^+$ (*blue circles*), 100mM $K^+$ (*orange triangles*), and 100mM $Rb^+$ (*pink squares*) using protocols depicted in Figure 5,6. Currents were normalized to the maximum value recorded in the corresponding paired 100mM $K^+$ condition in the same oocyte, then averaged and presented here as mean ± SEM. Replicates of n= cells, N= biological replicates; Shaker IR $2K^+$: n= 10, N=3, Shaker IR $100Rb^+$: n=8, N=2, K456E $2K^+$: n=5, N=2, K456E $100K^+$: n=5, N=2, T449V K456E $2K^+$: n= 10, N=3, T449V K456E $100Rb^+$: n= 6, N=3, T449V $2K^+$: n=10, N=2, T449V $100Rb^+$: n=9, N=2. **b**. Conductance-Voltage (*G-V*) relations were obtained using tail currents normalized for driving force for Shaker IR-K456E (*diamonds*) and Shaker IR-T449V K456E (*inverted triangles*) versus Shaker IR (*circles*) in 2mM extracellular $K^+$ recorded in TEVC using protocols depicted in Figure 6. Replicates of n= cells, N= biological replicates; Shaker IR: n=7, N=4, K456E: n=13, N=5, T449V K456E: n=11, N=3. Data represented as mean ± SEM. **c.** The Boltzmann equation was fit to the G-V curves of individual oocytes to obtain values of V1/2 (midpoint) and steepness (z), then averaged and presented here. Values of n indicate the number of oocytes studied, and values of y indicate the number of independent biological replicates studied.

**Supplementary Movie 1,2: Movie 1.** Morphed cryo-EM structures of Kv2.1 in high, 300mM external $K^+$ (*8SD3,* 2.95 Å,*)* and low, ~1 mM external $K^+$ (*9o11,* 3.30 Å) exhibit distinct structural arrangements. Purple spheres represent potassium ions resolved in the selectivity filter of high extracellular $K^+$ structure. Labels are for side chain residues along the hypothesized allosteric pathway are rendered as sticks, colored as heteroatoms, and labeled on a single subunit, except Y367F which is displayed on all four subunits. Structures rendered in ChimeraX. **Movie 2**. Identical details as Movie 1, but a zoom view of the selectivity filter.
